# Kaempferol modulates cell-type-specific extracellular protein responses to spaceflight, including reduced extracellular CTBS

**DOI:** 10.64898/2026.12.11.772062

**Authors:** Julian Daniel Sunday Willett, JangKeun Kim, Robert Chen, Marissa Burke, Ciaran Hassan, Jeremy Wain Hirschberg, Paul Collier, Jacqueline Proszynski, Fay Ghani, Christina M. Caragine, Yasutaka Ikeda, Aina Gotoh-Katoh, Sheng Li, Hash Brown Taha, Qiuyang Zhang, Amber M. Paul, Nathaniel Robichaud, Cem Meydan, Neville E. Sanjana, Emile Van Den Akker, Abba Zubair, Afshin Beheshti, Peng Huang, Aidan Borg, Marissa Rosenberg, Maria Vella, Josef Borg, Joseph Borg, Christopher Mason

## Abstract

**Background:** Spaceflight alters immune and stress-response pathways and extracellular protein profiles. Kaempferol (KMP) is an anti-inflammatory flavonoid. We tested whether KMP modified cell-type-specific extracellular protein responses to spaceflight.

**Methods:** We profiled 92 cell-culture supernatants from PBMC, CD34+ hematopoietic progenitor, human erythroid progenitor (HEP), K562, and HEK293 cultures exposed to combinations of spaceflight and KMP treatment, where applicable, during a ∼3.5 day space mission. Extracellular proteins were quantified using nELISA. Analyses included limma-based modeling, gene-set enrichment, and cross-cell-type meta-analysis.

**Results:** Across cell-type-specific and meta-analysis results, 78 unique proteins showed significant spaceflight-associated differences without KMP. Cognate genes were enriched in immune signaling pathways and 33/78 encoded strictly intracellular proteins, but associations were cell-type-specific. KMP was associated with lower extracellular TFRC (meta-analysis Log2FC −0.20), a regulator of iron uptake and ferroptosis susceptibility. Under flight conditions, KMP was also associated with lower extracellular CTBS (meta-analysis Log2FC −0.50), a lysosomal di-N-acetylchitobiase.

**Discussion and Conclusions:** These findings support further evaluation of TFRC and CTBS as candidate KMP-responsive extracellular signals during spaceflight.

## Introduction

Spaceflight alters cellular molecular networks in ways that may contribute to adverse health effects^1^. The secretome comprises proteins and other molecules released by cells and can provide biomarkers of physiological and pathological processes^2,3^. Our group has previously studied changes in the human secretome during spaceflight in whole blood, finding changes in proteins enriched in the brain, coagulation, and oxidative stress^4^. These data suggest that the secretome can serve as a means of evaluating cellular injury, physiological stress, and other induced changes, while being readily accessible from centrifuged, minimally invasive blood samples. We have also found variation in spaceflight-mediated changes at the cell-type level by deconvolving results from whole-blood-derived plasma specimens^4^.

Extensive work has been done to investigate and engineer countermeasures for anticipated and observed microgravity-mediated pathologies. Therapies have been designed to reduce the risk of spaceflight-associated neuro-ocular syndrome through application of lower body negative pressure^5^. Aerobic and anaerobic exercise are already used to reduce deconditioning and loss of bone mass^6,7^. Pharmacological countermeasures have been explored to counteract pro-inflammatory changes that accompany spaceflight^8^ and radiation^9^, with consequences including cell injury and death^10^.

Kaempferol (KMP) is a naturally derived flavonoid that can inhibit NF-κB activity and the release of pro-inflammatory cytokines, such as TNF-α, in *in vitro* and *in vivo* models^11^. Human studies report that KMP reduces circulating inflammatory biomarkers in patients with type 2 diabetes and those with regular cigarette use^11^. KMP improved exercise performance and reduced fatigue in mice while serving as an antioxidant, upregulating superoxide dismutase and glutathione peroxidase cellular activity to protect against injury^12^. Given that we previously observed pro-inflammatory cytokine release in the human secretome during short-duration spaceflight^13^, we aimed to determine if KMP could counteract such secretome changes in cell-type specific cultures while in orbit.

Multiple *in vitro* cell samples were flown on a short-duration space mission (Fram2), some treated with KMP and some without, with matched ground controls treated identically. We compared results across aliquots, evaluating KMP’s effect and its effect on spaceflight-mediated changes. Spaceflight-associated extracellular protein changes were cell-type specific, and KMP-treated flight samples showed lower abundance of extracellular CTBS, a lysosomal enzyme, identifying this protein as a candidate KMP-responsive signal for orthogonal validation. Moreover, the direction of the CTBS association was unchanged across sensitivity analyses, although it was not significant after leaving out any single PBMC mission cohort.

## Results

### Samples

We studied 92 unique aliquots of cell-type specific cultures exposed to combinations of spaceflight and kaempferol (KMP), all flown on a single short-duration space mission. The mission lasted approximately 3.5 days, including launch, atmospheric exit, spaceflight, and atmospheric re-entry. Of these aliquots, 48 were peripheral blood mononuclear cells (PBMCs), 22 were purified CD34+ cells, 12 were human erythroid progenitor (HEP) cultures, 6 were K562 cells, and 4 were HEK293 cells (**Figure 1**). Blood cell cultures were chosen given that human space studies emphasize blood draws because they are easy to obtain and have limited effect on operational readiness.

**Figure 1.**
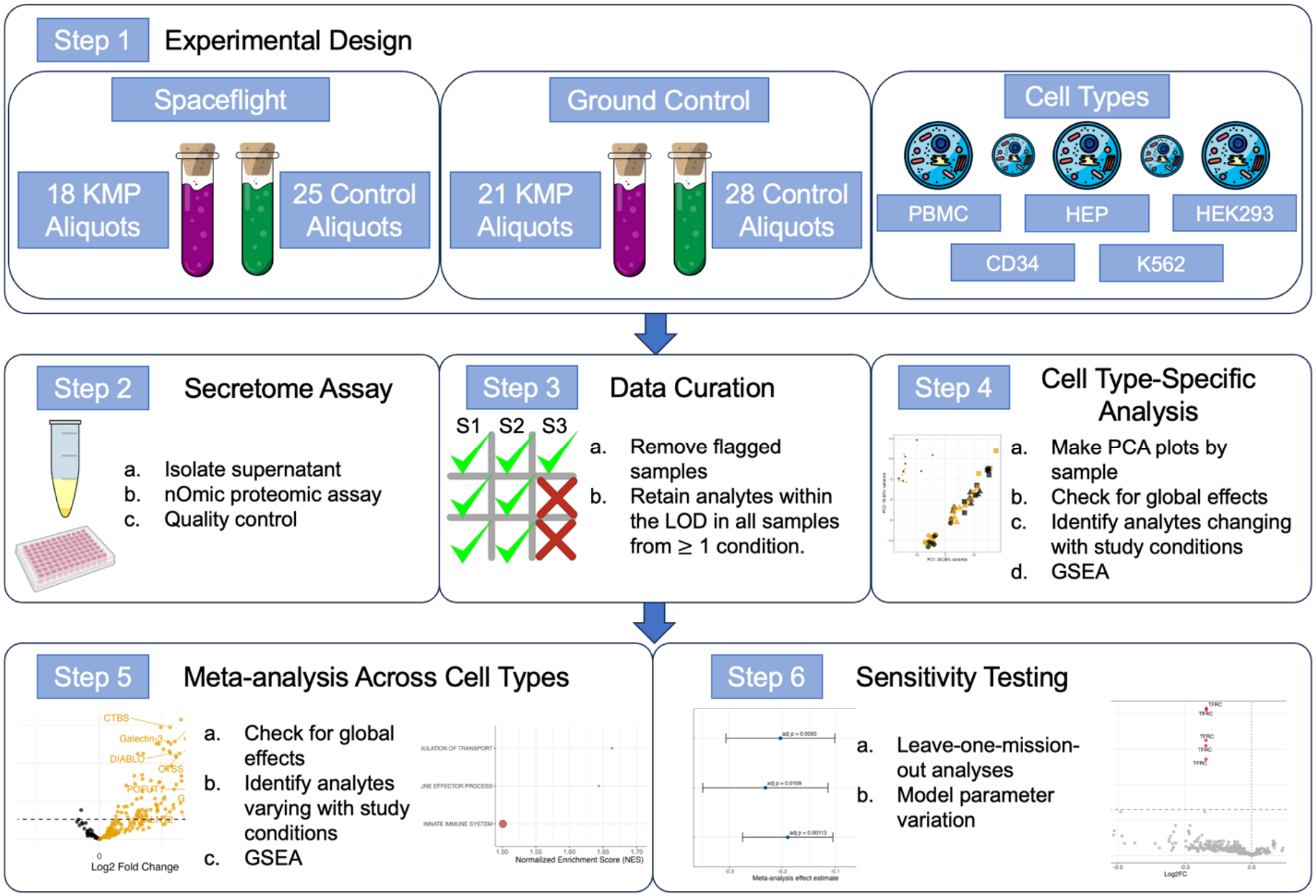
Study design. PBMCs, CD34+ cells, human erythroid progenitor (HEP) cultures, K562 cells, and HEK293 cells were aliquoted and exposed to spaceflight, treated with kaempferol (KMP), or both, with controls otherwise treated identically. Only PBMCs, CD34+ cells, and HEP cultures had more than one specimen treated with KMP, with one K562 sample treated with KMP. Supernatant was isolated and assayed for proteins using the nELISA platform (Nomic Bio) to evaluate the secretome. Quality control was implemented and remaining data were evaluated with limma for the effect of spaceflight and KMP on individual cell-type specific aliquots, with results meta-analyzed. Sensitivity analyses assessed the robustness of KMP findings.

All non-PBMC cells were newly plated and specifically prepared for the mission. Of PBMCs, aliquots from the original donor cohort from two other short-duration space missions of similar length (n = 16 and n = 16), not exposed to prior spaceflight, were also prepared and flown on this mission. This enabled us to assess intrinsic variation between missions, here referred to as mission effect. For PBMCs, there were four specimens for each condition for each mission, that is, each combination of flight or ground with KMP or control. Duplicates of PBMC specimens were present in both plates, enabling investigation of plate effect, and we did not count duplicates as independent samples using donor IDs to model plate effect. PBMCs also had crew identifiers, enabling the modeling of cell origin-based effects.

Only PBMCs, CD34+ cells, and HEP cultures were treated with KMP in more than one aliquot. The other cell types were solely used to evaluate spaceflight effect (**Supplemental Table 1**). Half of PBMC samples were treated with KMP (n_KMP_ = 24; n_control_ = 24), 8 CD34+ cell samples were treated with KMP (n_KMP_ = 8; n_control_ = 14), 6 HEP culture samples were treated with KMP (n_KMP_ = 6; n_control_ = 6), 1 K562 cell sample was treated with KMP (n_KMP_ = 1; n_control_ = 5), deemed insufficient for robust analysis, and 0 HEK293 cell samples were treated with KMP (**Supplemental Table 1**).

### Sample analysis and quality control

Following the study, all specimens were centrifuged within 4 h and stored at −80°C. Protein concentrations in the supernatants were later assayed by nELISA using the Nomic platform, quantifying 986 analytes, with pre- and post-analytic assay-level quality control (QC). To focus on higher-quality analytes in each cell-type specific culture, we evaluated the proportion of samples where each analyte was within the limits of detection (LOD). We solely retained analytes that were within LOD across all samples in at least one of the experimental groups, representing combinations of exposure to spaceflight and KMP (**Supplemental Table 1**). After implementing these inclusion criteria, most studied analytes were within LOD in at least half of all specimens (**Supplemental Table 2**). For PBMCs, 266 analytes were retained after implementing the above QC with 243 defined across at least 50% of samples (91.4% of the 266), CD34+ cells 124 analytes with 124 defined across at least 50% of samples (100%), HEP cultures 334 analytes with 332 defined (99.4%), K562 cells 580 analytes with 508 defined (87.6%), HEK293 cells 381 analytes with all 381 defined (100%) (**Supplemental Table 2**). To avoid missingness in our analyses, we imputed values for those beyond LOD, using the closest LOD value.

To evaluate sample-level quality control issues, we generated principal component (PC) plots from curated single-analyte data. Upon removing a PBMC specimen and its duplicate on the other plate that deviated from other specimens, the first two PBMC principal components explained 58% of inter-sample variance in analyte concentrations when considering all samples, including duplicates (**Supplemental Figure 1A**). When we removed duplicate specimens, with all remaining specimens on solely one plate, the first two PCs explained 45% of inter-sample variance. When we removed duplicate specimens from the other plate so the main mission samples, mission 1, were all on one plate and the other missions on the other, the first two PCs explained 59% of inter-sample variance. For other cell aliquots, the first two CD34+ cell principal components explained 58% of inter-sample variance (**Supplemental Figure 1B**). The first two principal components for HEP cultures explained 55% of inter-sample variance (**Supplemental Figure 1C**). The first two principal components for K562 cells explained 68% of inter-sample variance (**Supplemental Figure 1D**). The first two principal components for HEK293 cells explained 78% of inter-sample variance (**Supplemental Figure 1E**). The first two principal components for all cells evaluated together explained 47% of inter-sample variance (**Supplemental Figure 1F**). While PCs explained more variance in K562 and HEK293 cells, these cells had no analyzed aliquots treated with KMP, so PCs solely explained variance given spaceflight, versus effects of spaceflight and KMP.

### Global effect of spaceflight and kaempferol on the secretome

To determine whether spaceflight and KMP broadly affected the secretome, we produced global permutational multivariate analysis of variance (PERMANOVA) models to evaluate the roles of these exposures across all analytes, while accounting for applicable experimental covariates. After correcting for multiple testing, the effect of spaceflight was globally significant (FDR = 7.3 x 10^-4^) in PBMCs and the meta-analysis (FDR = 0.009) across cell types (**Supplemental Table 4, Supplemental Figure 2**).

KMP effect was not globally significant (FDR > 0.05) in any individual cell type or the meta-analysis. Mission and plate effects were significant in PBMCs (FDR = 5.5 x 10^-4^ and FDR = 5.5 x 10^-4^, respectively), while plate was not separately evaluated in the other cell populations because measurements from the same biological sample were treated as replicates rather than independent samples (**Supplemental Table 4, Supplemental Figure 2**). Mission and plate were incorporated as applicable covariates in later modeling.

### Spaceflight effect on single analytes in the secretome

To identify analytes differentially present in supernatant given spaceflight, and thus candidate targets for KMP, we used limma to model spaceflight’s effect on extracellular protein concentrations only in control specimens^14^. We corrected all results for multiple testing using the Benjamini-Hochberg method^15^.

Among the 235 analytes for PBMCs that survived data inclusion when recomputing analytes to include when evaluating solely control specimens (**Supplemental Table 2**), there were 46 analytes that were significantly differentially abundant in supernatant after correcting for multiple testing (FDR ≤ 0.05) with 67 suggestive of differential presence in supernatant (FDR ≤ 0.10). Many were upregulated and known to be intracellular (85% were known to be intracellular or can be intracellular or extracellular), which could suggest that cell injury or death mediate their changes (**Figure 2A**, **Supplemental Tables 3 and 5, Supplemental Figure 3A**). The most upregulated analytes included S100A11 (Log_2_FC 1.70; p_adj_ = 4.8 x 10^-5^), MDH1 (Log_2_FC 1.06; p_adj_ = 5.7 x 10^-6^), IL-16 (Log_2_FC 1.05; p_adj_ = 1.5 x 10^-4^), S100A4 (Log_2_FC 0.95; p_adj_ = 1.7 x 10^-3^), and GAPDH (Log_2_FC 0.91; p_adj_ = 1.8 x 10^-4^). The two significantly downregulated analytes included PDGFA (Log_2_FC −0.31; p_adj_ = 0.05) and IFNGR1 (Log_2_FC −0.17; p_adj_ = 0.05). S100A11 is typically located in the nucleus and cytoplasm and plays roles in signal transduction, with increased levels observed in inflammatory diseases including osteoarthritis, rheumatoid arthritis, and infection^16^. A change in MDH1 was also observed in differential expression analysis given spaceflight, with our directional change matching plasma exosomal findings^17^ (**Supplemental Table 3**), which is cytoplasmic protein that contributes to intracellular redox reactions. It also primes innate immunity signaling, enabling type I interferon production and host immune homeostasis^18^. IL-16, with our study’s differential expression direction matching PBMC mRNA changes given spaceflight, is a secreted protein and modulates T cell activation and was significantly increased in a human heart-chip model after spaceflight^19^. S100A4, which can be intracellular or secreted, was upregulated in rat cardiac tissue after hindlimb unloading^20^ and has roles in physiological and dysregulated inflammatory responses^21^. GAPDH, a predominantly intracellular protein, is involved in glycolysis and has been noted to have increased activity given spaceflight^22^. PDGFA is a secreted protein that is upregulated in mouse thymus and spleen given spaceflight, supporting cell-type specific changes of spaceflight^23^. IFN-*γ*, with IFNGR1 as a subcomponent of its receptor in the cell membrane, is downregulated in microgravity^24^.

**Figure 2.**
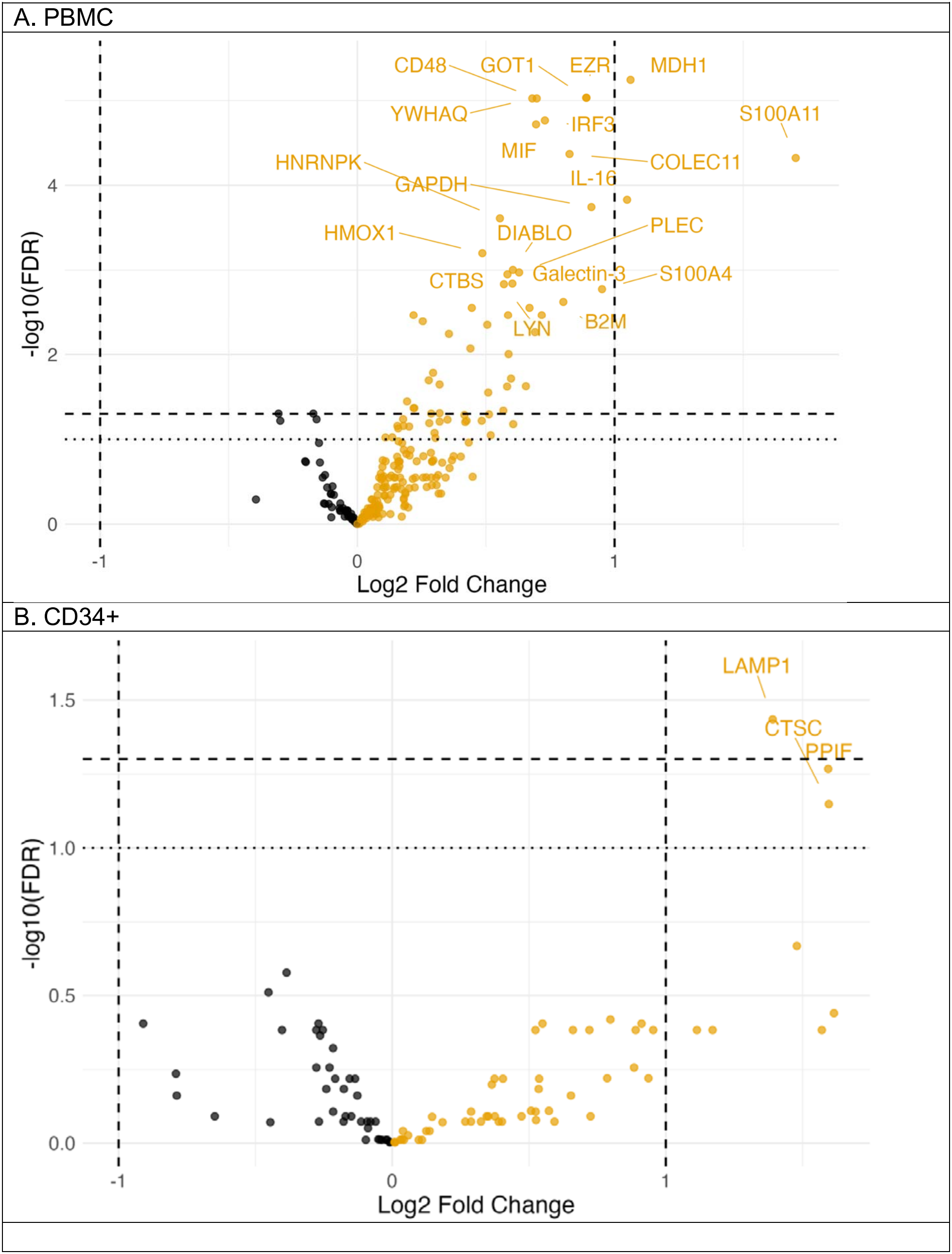
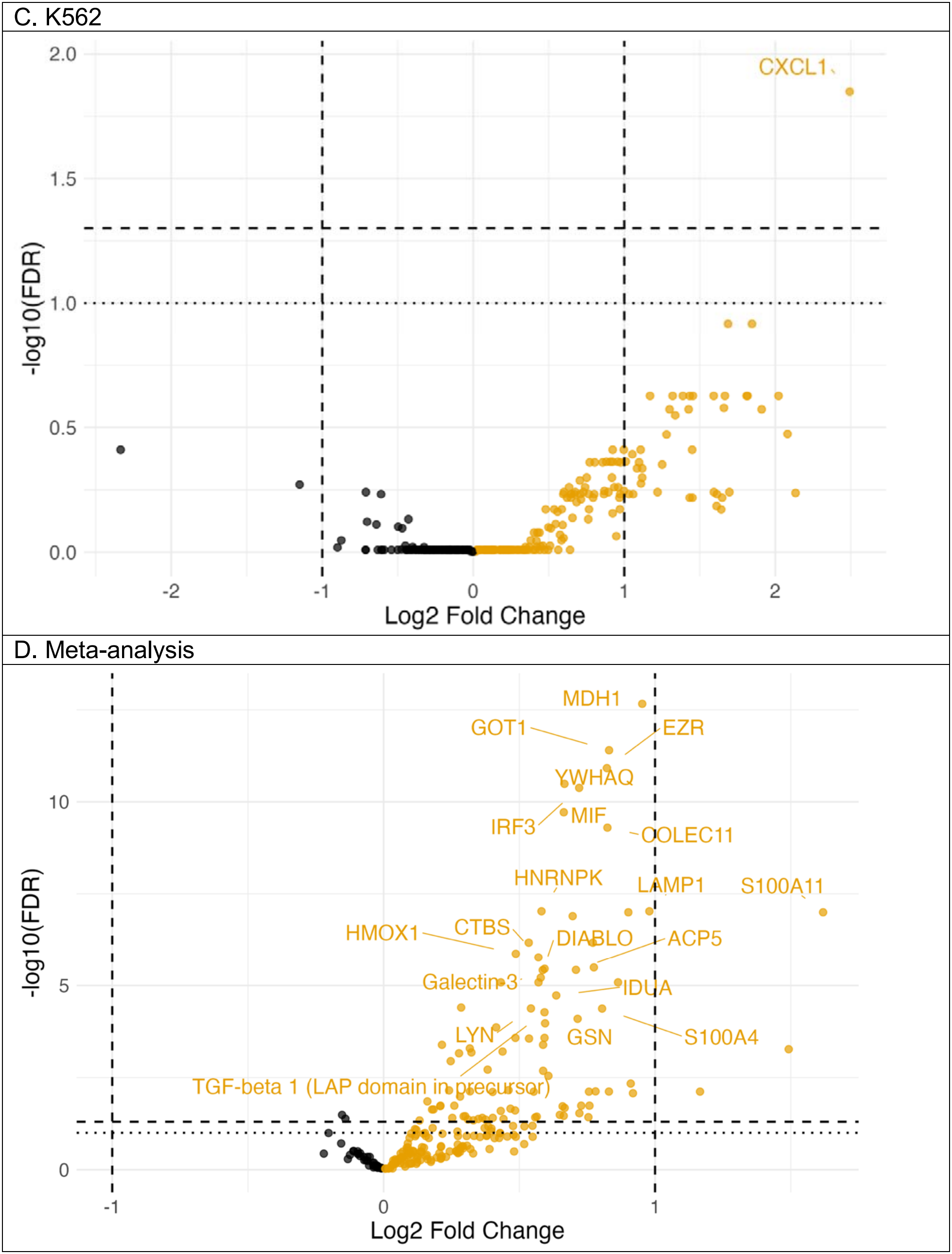
Analytes with significantly differential extracellular abundance given spaceflight, after correcting for multiple testing using the Benjamini-Hochberg procedure. Only samples not exposed to kaempferol were analyzed. For plots with more than twenty hits, only the top hits are highlighted. (D) Meta-analysis of all analytes that were retained after quality control in at least three of the five tested cell types while excluding those with I² > 25% across cell types, with only the top twenty most differentially abundant analytes shown.

On evaluating the 94 retained analytes for CD34+ cells (**Supplemental Table 2**), we found a more restricted response phenotype. Specifically, one protein was significantly differentially present in supernatant (FDR ≤ 0.05), and 3 showed suggestive differences in the supernatant (FDR ≤ 0.10) (**Figure 2B, Supplemental Table 6**). Upregulated analytes included PPIF (Log_2_FC 1.59; p_adj_ = 0.054), CTSC (Log_2_FC 1.60; p_adj_ = 0.07), and LAMP1 (Log2FC 1.39; p_adj_ = 0.04); all are known to be intracellular or can be intracellular or extracellular (**Supplemental Figure 3B**). The PPIF directional change in our study matched PBMC mRNA changes given spaceflight (**Supplemental Table 3**).

The protein is generally limited to the mitochondrion and governs reactive oxygen species (ROS) surges in cell stress responses and ischemic reperfusion injuries^25^. CTSC, located in the lysosome and immune cell secretory granules, activates the TNF-*α* pathway that can exacerbate inflammatory reactions, with CTSC upregulated in severe COVID-19 pneumonia^26^. LAMP1, with a PBMC mRNA differential expression pattern matching that in our study, is predominantly intracellular and is less expressed in NK cells given simulated microgravity^27^. CTSC and LAMP1 are lysosomal, with lysosomal dysfunction relevant to age-related disease and observed in spaceflight^28^.

Among the 285 retained analytes for HEP cultures (**Supplemental Table 2**), no analytes reached the significance or suggestive threshold (FDR ≤ 0.10) (**Supplemental Table 7, Supplemental Figure 4**). Among the 335 analytes retained in K562 cells (**Supplemental Table 2**), 1 was significantly differentially present in supernatant (**Figure 2C, Supplemental Table 8**). The upregulated analyte was CXCL1 (Log_2_FC 2.49; p_adj_ = 0.01). CXCL1 is a secreted protein with a role in innate immunity^29^. Across the 381 retained analytes in HEK293 cells (**Supplemental Table 2**), no analytes were significantly differentially expressed (**Supplemental Table 9, Supplemental Figure 4**).

We then evaluated these statistics together by meta-analyzing their results. We meta-analyzed analytes that independently passed quality control in at least three of the five cell-type specific cultures to focus on more generalizable trends. This left us with 244 analytes, which we evaluated after Benjamini-Hochberg multiple-testing correction. We then focused on analytes with minimal heterogeneity across cell populations, yielding 60 analytes significantly differentially present in supernatant given spaceflight (FDR ≤ 0.05), with 71 suggestive of changes (FDR ≤ 0.10), (**Figure 2D, Supplemental Table 10**). The analytes included S100A11 (Log_2_FC 1.62; p_adj_ = 1.0 x 10^-7^), ANXA4 (Log_2_FC 1.49; p_adj_ = 5.4 x 10^-4^), the lysosomal membrane protein LAMP1 (Log_2_FC 0.98; p_adj_ = 9.3 x 10^-8^), MDH1 (Log_2_FC 0.95; p_adj_ = 2.2 x 10^-13^), and GOT1 (Log_2_FC 0.83; p_adj_ = 4.0 x 10^-12^). Of these 60 analytes, 78% are known to be intracellular or could be intracellular or extracellular (**Supplemental Figure 3C**). ANXA4 (annexin A4) is a cytoplasmic/membranous protein that plays roles in apoptosis^30^. GOT1 is a cytoplasmic protein and is elevated in human serum in spaceflight versus pre-flight^31^.

### Gene-set enrichment of spaceflight’s effect on the secretome

We next ran gene-set enrichment analysis on our single-analyte results. For meta-analyzed results, we removed analytes that demonstrated heterogeneity across cell types. We evaluated changes in hallmark, canonical, and Gene Ontology (GO) Biological Process (BP) pathways using an FDR threshold of 0.25, per Broad Institute guidance^32^.

In PBMCs, spaceflight-associated changes were enriched in pathways relevant to fatty acid metabolism (normalized enrichment score (NES) 1.80; p_adj_ = 0.01), an elevated UV response (NES 1.62; p_adj_ = 0.11), hypoxia (NES 1.54; p_adj_ = 0.20), and glycolysis (NES 1.46; p_adj_ = 0.23) (**Figure 3A, Supplemental Table 11**). Fatty acid metabolism was enriched in the NASA Twins Study and another study investigating changes in the kidneys of multiple mouse strains exposed to spaceflight^33,34^. An elevated UV response was observed in a study of cell-free RNA in humans on the Inspiration4 mission^13^.

**Figure 3.**
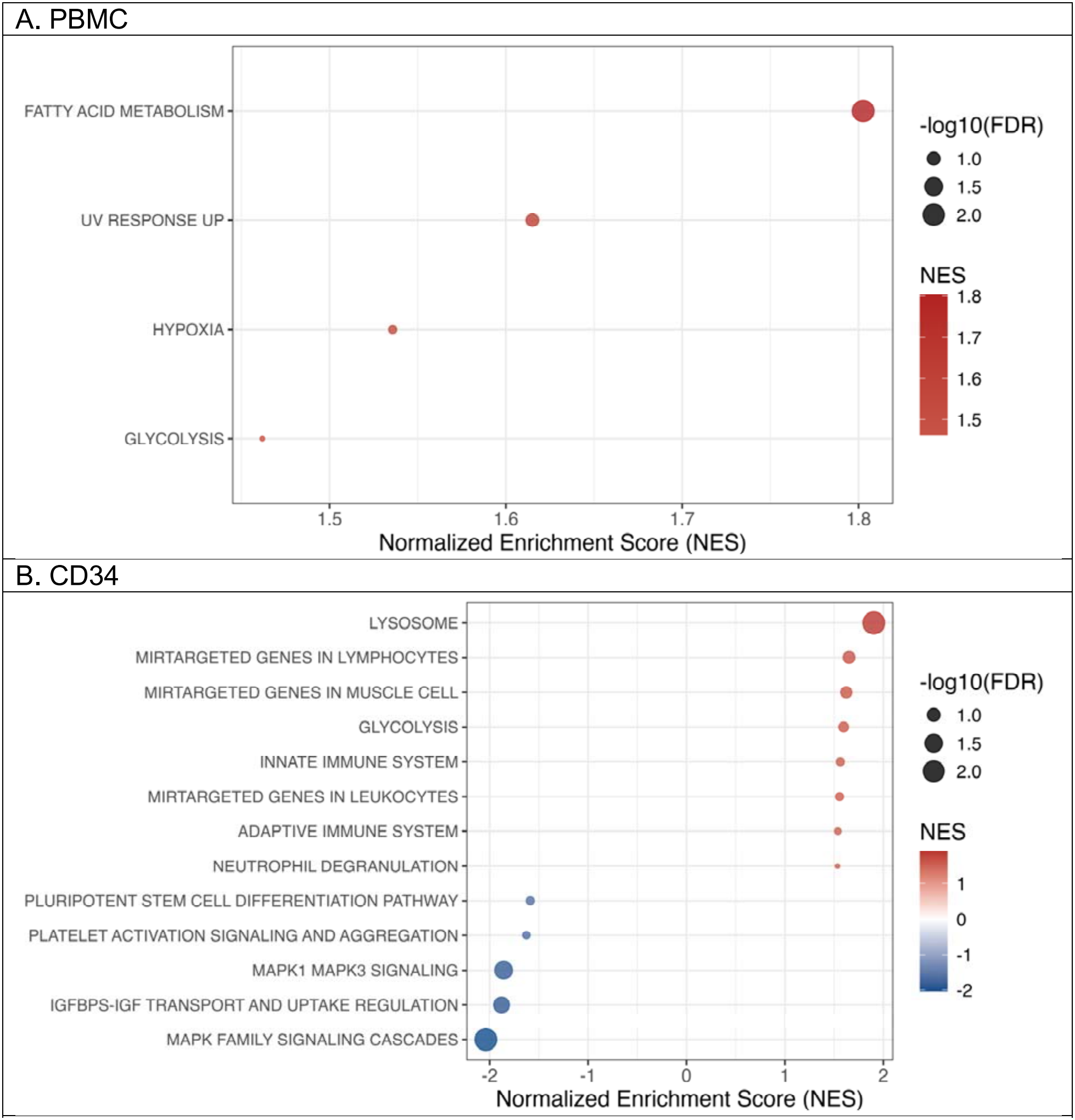
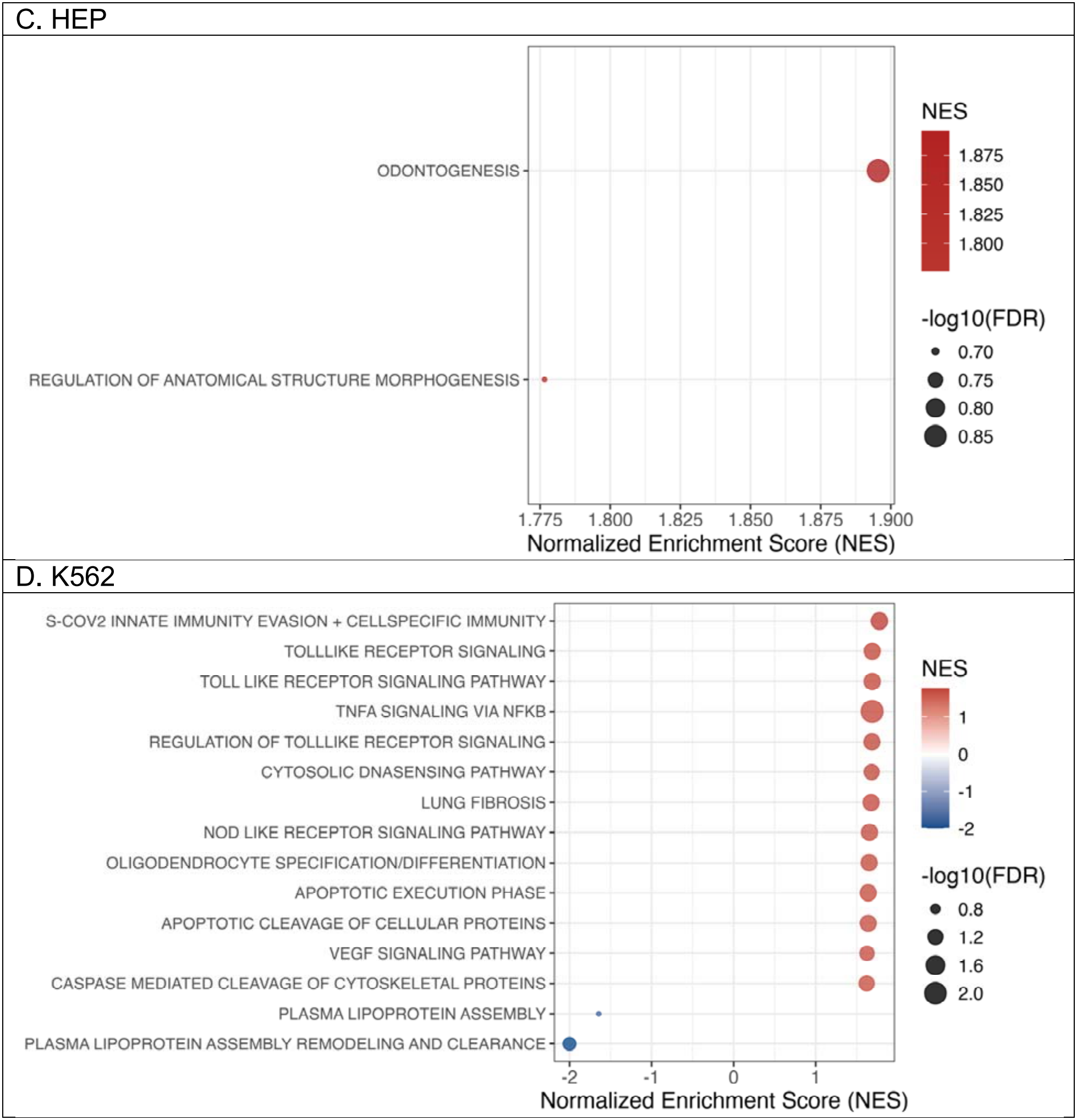
Gene-set enrichment for cell-type specific flight versus ground effects, focusing on multiple-testing corrected significant results (FDR ≤ 0.25, per Broad Institute guidance) in the hallmark, canonical, and GO BP pathways. No pathways reached adjusted significance for HEK293 cells or a meta-analysis of all cells.

Reduced oxygen partial pressure occurs in pressurized aerospace environments^35^. Hypoxia pathway upregulation has been observed with galactic cosmic radiation exposure in 3D microvessel cell cultures, which was improved by the microRNA antagomir^9^. Metabolites relevant to glycolysis were increased in liver tissue from mice exposed to spaceflight^36^.

Changes in CD34+ cell analytes were enriched in pathways relevant to lysosomal biology (NES 1.90; p_adj_ = 0.007), MAPK family signaling cascades (NES = −2.04; p_adj_ = 0.007), MAPK1/MAPK3 signaling (NES = −1.86; p_adj_ = 0.03), regulation of insulin-like growth factor transport and uptake by its binding proteins (NES = −1.88; padj = 0.05), and miRNA-targeted genes in lymphocytes (NES = 1.65; padj = 0.12), among others (**Figure 3B, Supplemental Table 12**). Given our observation of typically intracellular proteins detected in the supernatant, the upregulated lysosomal pathways could represent cell injury. There is limited experimental evidence on lysosomal changes in spaceflight, with papers suggesting that such changes may be relevant to microgravity-associated bone loss^37^. Simulated microgravity can suppress MAPK pathway response to bacterial infection^38^. Changes in miRNAs given spaceflight have been observed in humans and rodents, with some miRNAs regulating simulated deep space radiation response in human 3D vascular constructs^39^.

Changes in HEP culture analytes were enriched in pathways relevant to odontogenesis (NES = 1.90; p_adj_ = 0.14) and regulation of anatomical structure morphogenesis (NES = 1.78; p_adj_ = 0.20) (**Figure 3C, Supplemental Table 13**). Others have observed changes in osteocyte methylation given spaceflight^40^ with Space Omics and Medical Atlas (SOMA) data reporting upregulation of odontogenesis in multiple cell types when comparing postflight to preflight RNA changes^17^, which could be capturing changes in pathways related to general bone remodeling. An increase in the regulation of anatomical structure morphogenesis pathway was similarly observed in SOMA across multiple cell types’ RNA differential expression^17^. Others reported on changes in morphogenesis-related genes given spaceflight in germ cell models^41^.

Changes in analytes in K562 cells were enriched in pathways relevant to TNF-*α* signaling via NF-*κβ* (NES 1.69; p_adj_ = 0.009), SARS-CoV-2 innate immunity evasion and cell-specific immune response (NES 1.78; p_adj_ = 0.05), the toll-like receptor signaling pathway (NES 1.69; p_adj_ = 0.05), the NOD-like receptor signaling pathway (NES = 1.66; p_adj_ = 0.05), and apoptotic execution phase (NES = 1.64; p_adj_ = 0.05), among others (**Figure 3D, Supplemental Table 14**). TNF-*α* is significantly increased after spaceflight^13^, and subclinical virus reactivation, specifically varicella-zoster virus, can occur with spaceflight^42^. Also, CD4+ immune cells have increased H3K27ac on immune pathways, such as Toll-like receptor pathways, during spaceflight, which would increase cognate gene transcription^43^. The NOD-like receptor signaling pathway, also upregulated in SOMA RNA studies^17^, is involved in innate immunity, contributing to MHC molecule transcription to inflammation initiation through playing a role as sensing molecular relevant to stress and infection^44^. No pathways in HEK293 cells or the meta-analyzed results were enriched (**Supplemental Tables 15-16**).

### Kaempferol effect on the secretome

To evaluate the role of KMP as a countermeasure for spaceflight-related changes by studying its effect on extracellular protein concentration, we developed a multivariable model using limma to assess the effects of KMP and spaceflight, as well as their interaction^14^. Only PBMC, CD34+, and HEP culture aliquots were treated with KMP in our study. While one K562 cell aliquot on the ground was treated with KMP, we did not include it in our multivariable analysis given the limited sample size. We meta-analyzed these cell-type specific results for a summative model, similarly to the control-only analysis. We evaluated KMP’s effect by focusing on analytes differentially present in supernatant (FDR ≤ 0.05). We also evaluated for changes in only those analytes that were differentially expressed with spaceflight. We repeated the analysis in meta-analyzed results (**Supplemental Figure 5**).

PBMCs and the meta-analyzed results had one analyte (TFRC) significantly associated with KMP across all analytes tested, although the global KMP effect was not significant. For the model evaluating KMP effect, accounting for changes given spaceflight, KMP was associated with lower extracellular TFRC (PBMC Log_2_FC −0.20; p_adj_ = 2.6 x 10^-3^. Meta Log_2_FC −0.20; p_adj_ = 7.3 x 10^-5^) (**Figure 4**). Soluble TFRC is produced from the cleavage of cell membrane-bound TfR1 or exosomal release and can reflect cellular iron demands^45,46^. While this protein, which exists intracellularly and extracellularly, was not significantly differentially abundant in CD34+ cells and HEP cultures (**Supplemental Figure 6**), the direction of effect was identical in all three treated cell populations, and the direction of effect in PBMCs was observed across all PBMCs stratified by mission origin (**Figure 5**). Further, changes in other proteins involved in ferroptosis and oxidation protection, such as GPX4 (PBMC Log_2_FC = −0.17) and HMOX1 (PBMC Log2FC = −0.026), were also predominantly negative with solely TFRC significant after correcting for multiple testing^47,48^. The TFRC directional change matched that of exosomal changes in astronaut whole blood samples (**Supplemental Table 3**), and KMP is believed to reduce TFRC stability^49^. Beyond this change, FST approached significance only in PBMCs (Log_2_FC = 0.22; padj = 0.05). FST, or follistatin, is increased in acute and chronic inflammatory conditions^50^.

**Figure 4.**
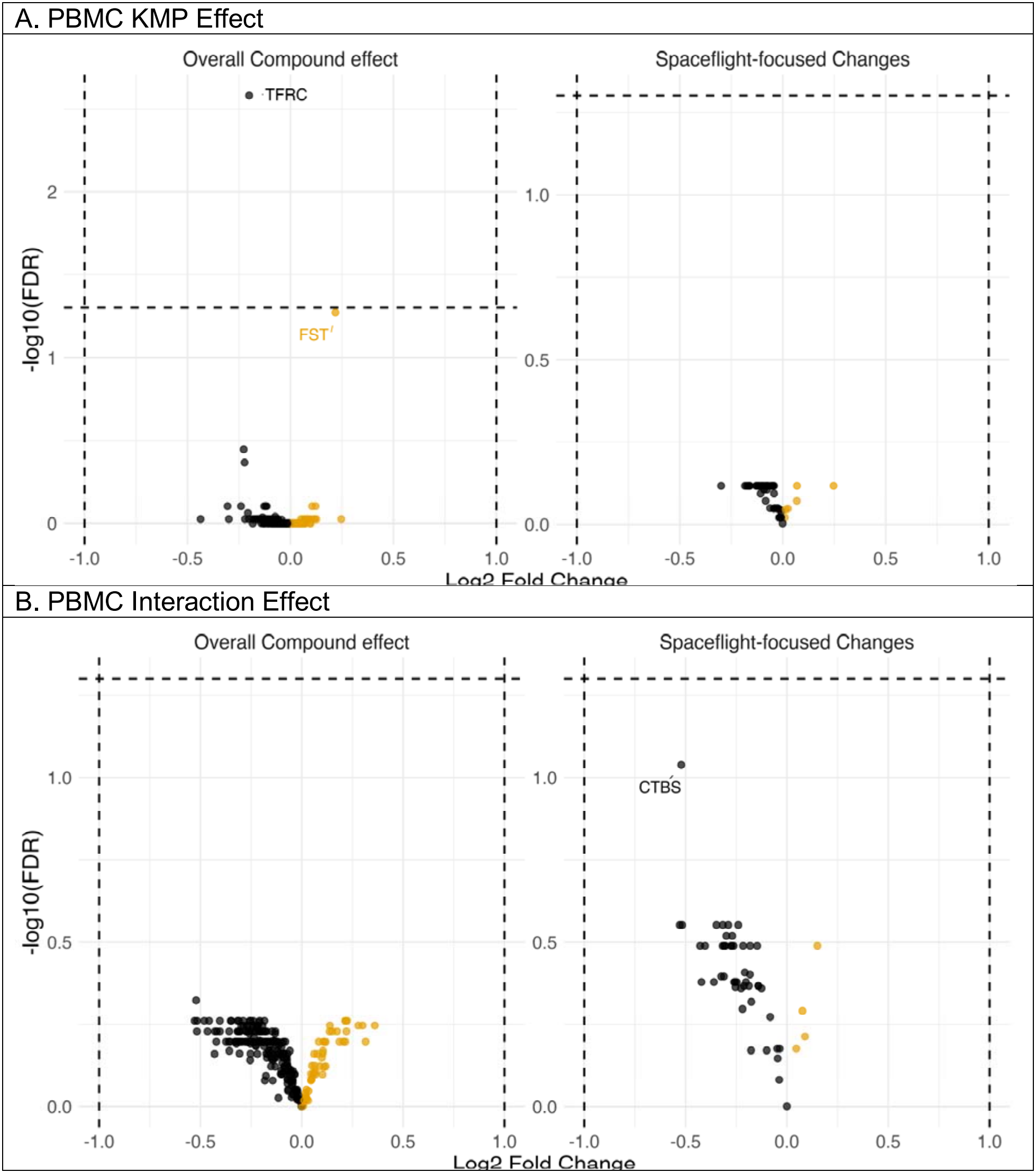
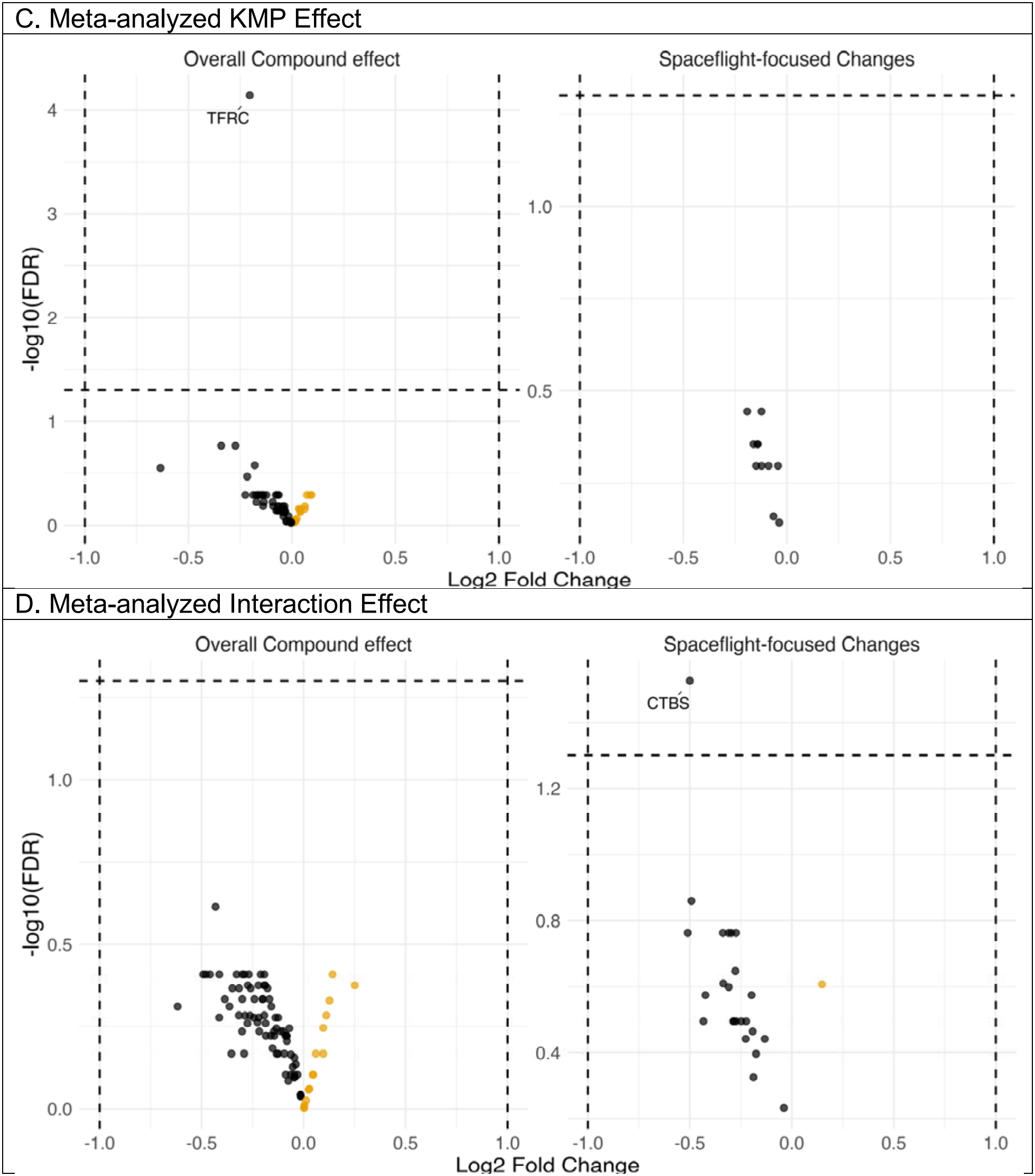
Kaempferol treatment and treatment-location interaction volcano plots for PBMC and meta-analyzed cell population results. For the kaempferol effect analysis, meta-analyzed results focus on analytes that passed quality control in all three cell-type specific aliquots. For the interaction effect analysis, only those analytes that passed quality control in PBMCs and CD34+ cell-type specific aliquots and multiple-testing-corrected significant spaceflight-induced secretome changes were emphasized. P-values were adjusted using the Benjamini-Hochberg method.

**Figure 5.**
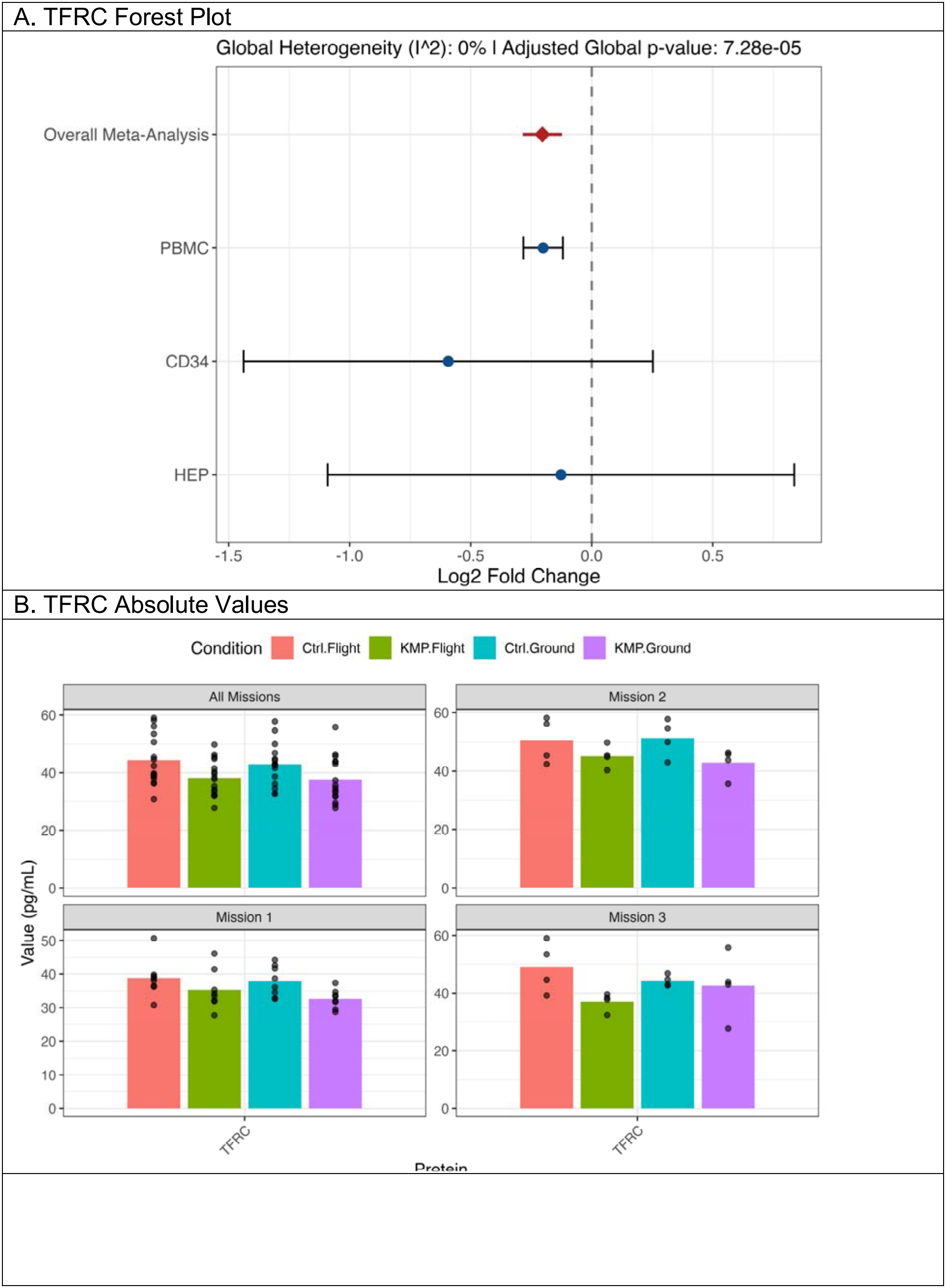
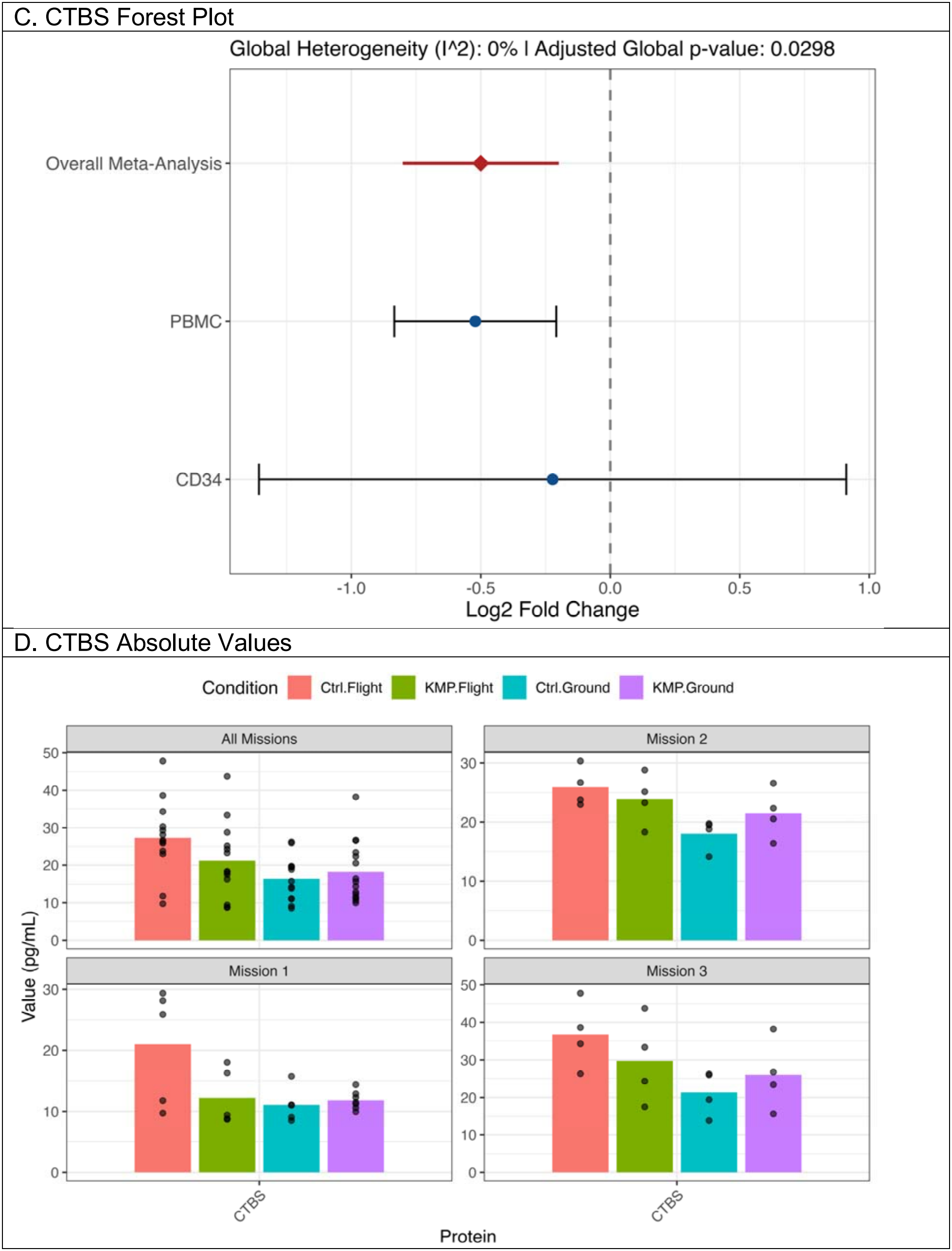
Forest and bar plots for kaempferol treatment and interaction effect across cell types, with bar plot values representing values from PBMCs across missions. Values beyond limits of detection are not shown. P-values were adjusted using the Benjamini-Hochberg method.

In the meta-analysis, one analyte (CTBS) showed an interaction between KMP and spaceflight opposite in sign to its spaceflight effect, consistent with a candidate countermeasure effect (**Figure 4**). For our model evaluating KMP’s effect on only analytes that varied with spaceflight, so solely those curated signals significantly differentially abundant in the control-only meta-analysis for spaceflight-mediated changes, our data suggest KMP counteracts the spaceflight-mediated changes in CTBS with a significant interaction term (Meta Log_2_FC −0.50; p_adj_ = 0.030) (**Figure 4**). The signal’s effect direction was negative in PBMCs and CD34+ cells, with the direction consistent across PBMCs sourced from different missions (**Figure 5**). CTBS is a lysosomal enzyme involved in glycoprotein metabolism^51^, with accumulation outside the cell suggesting cell injury or other changes. Reduction in abundance could suggest that KMP counteracts cell injury or other changes, given spaceflight.

### Gene-set enrichment of kaempferol’s effect, and its interaction with spaceflight, on the secretome

In PBMCs, pathway-level changes were solely observed when evaluating the interaction between KMP and spaceflight across all analytes, not restricting them to those differentially expressed with spaceflight. Changes were enriched in regulation of cell response to a growth factor stimulus (NES = 2.40; p_adj_ = 0.05), cellular response to peptide hormone stimulus (NES = −2.00; p_adj_ = 0.05), response to growth factor (NES = 1.91; p_adj_ = 0.16), fibrin clot formation (NES = 2.21; p_adj_ = 0.16), and negative regulation of transmembrane serine-threonine kinase signaling pathway (NES = 2.21; p_adj_ = 0.18), among others (**Supplemental Figure 7A, Supplemental Table 17**). Regulation of cell response to growth factors was similarly upregulated in SOMA RNA of cell-specific populations^17^, and modulation of signaling has been seen in prior experimental studies of hematopoietic stem cells^52^. Fibrin clot formation was also upregulated in SOMA RNA for blood cell specific populations, with other work from our group studying a different space mission finding upregulation in blood coagulation given spaceflight^4^.

Pathway level changes were also observed in multiple CD34+ analyses. For KMP effect across all analytes that passed QC in CD34+ cells, the IL-10 signaling pathway was downregulated (NES = −1.83; p_adj_ = 0.02). For interaction effect across all analytes that passed QC, enriched pathways included hypoxia response (NES = −1.84; p_adj_ = 0.02) and lung fibrosis (NES = −1.82; p_adj_ = 0.12), among others. For interaction effect on analytes that changed with spaceflight, glycolysis was upregulated (NES = 1.65; p_adj_ = 0.05) (**Supplemental Figures 7B-D, Supplemental Tables 18-20**). IL-10 signaling was downregulated in our analysis of KMP effect, with experimental evidence suggesting upregulated IL-10 secretion in mice given spaceflight with human RNA-expression similarly upregulated given short-duration spaceflight^13,53^. Hypoxia and lung fibrosis relevant pathways were upregulated in RNA-based, short-duration SOMA studies^17^, as noted above. Significantly reduced oxygen content occurs even in pressurized aerospace environments^35^, and the direction of the interaction term suggests that KMP may antagonize this effect. Space radiation has been linked to lung injury^54^, which could lead to fibrosis, with our results suggesting KMP counteracting pathways associated with these changes. Glycolysis was downregulated in short-duration spaceflight in cell cultures and humans, with spaceflight known to influence glucose metabolism^55^, with KMP appearing to counteract pathways associated with this change. No pathways were enriched in the analysis for KMP effect when focusing on hits that changed with spaceflight.

The only HEP analysis with a significant pathway change was for interaction effect across all analytes for mTORC1 signaling (NES = 1.89; p_adj_ = 0.23) (**Supplemental Figure 7E, Supplemental Table 21**). The pathway is downregulated in most cells in SOMA for changes in RNA given short-duration spaceflight, with a study on endothelial cells finding microgravity to stimulate MTORC1 to inhibit autophagy with space radiation inhibiting it^56^.

The only meta-analysis that demonstrated a change was for interaction effect focused on analytes that changed with spaceflight. There was enrichment for neutrophil degranulation (NES = 2.30; p_adj_ = 0.01) and innate immune system (NES = 1.74; p_adj_ = 0.05) (**Supplemental Figure 7F, Supplemental Table 22**). Neutrophil degranulation was not elevated in a human short-duration spaceflight study^57^. Innate immunity is known to be disrupted given spaceflight, with reduced phagocytosis and macrophage oxidative burst and differentiation^58^.

### Sensitivity testing

While changes in TFRC and CTBS demonstrated a consistent directional effect across missions, with some variability in magnitude (**Figure 5**), we next evaluated if PBMCs from individual mission origins drove these associations. We removed PBMC samples by mission, reanalyzed PBMC data, and then meta-analyzed them with the other cell results.

When studying PBMCs for the KMP effect, the TFRC signal was reproduced following removal of Mission 3 (Log_2_FC = −0.19, p_adj_ = 0.026). While the signal significance was lost with consistent effect direction on removing missions 1-2, TFRC was not significant after correcting for multiple testing (Mission 1: Log_2_FC = −0.23, p_raw_ = 9.1 x 10^-4^, p_adj_ = 0.12; Mission 2: Log_2_FC = −0.20, p_raw_ = 5.4 x 10^-4^, p_adj_ = 0.14). When we removed Mission 1, we also had a hit for KMP effect in FST (Log_2_FC = 0.35, p_adj_ = 0.03). TFRC remained significant in the meta-analysis in all iterations of mission removal (Mission 1: Log_2_FC = −0.23, p_adj_ = 0.01. Mission 2: Log_2_FC = −0.20, p_adj_ = 0.010. Mission 3: Log_2_FC = −0.19, p_adj_ = 0.001), with no novel significant other signals (**Supplemental Figure 8A, Supplemental Table 23**).

The CTBS signal had roughly the same effect size and direction across the leave-one-mission-out (LOMO) analyses, although it was not significant after multiple-testing correction when any single mission was removed (Non-LOMO: Log_2_FC = −0.50, p_adj_ = 0.030; Mission 1: Log_2_FC = −0.47, p_adj_ = 0.06; Mission 2: Log_2_FC = −0.53, p_adj_ = 0.15; Mission 3: Log_2_FC = −0.46, p_adj_ = 0.27), which could suggest the result is sensitive to the reduced power of these sensitivity analyses with 16 of 48 PBMC samples removed in each sensitivity analysis (**Supplemental Figure 8B, Supplemental Table 24**).

We then altered our model by varying inclusion and exclusion of mission and plate barcode, and by using donor identifier as a stratifier for PBMCs. TFRC remained significant after multiple testing in all models, except for the one that removed all covariates (**Supplemental Table 25, Supplemental Figure 9**). Using FDR-corrected analyses, CTBS was directionally stable across all sensitivity models with significance retained in models that included mission as a covariate (FDR = 0.03 and FDR = 0.05, respectively) with FDR between 0.08 and 0.25 in three other models and 0.79 in the last (plate only, FDR = 0.08; FDR = 0.11, 0.25 and 0.79 in the remaining three models) (**Supplemental Table 26**). Given the role of mission origin and crew identifier in explaining variance in our study, their importance was expected (**Supplemental Table 4, Supplemental Figures 2 and 9**).

## Discussion

In this study, KMP treatment showed a significant KMP x spaceflight interaction for extracellular CTBS in the meta-analysis of PBMC and CD34+ cultures (log2FC −0.50, padj = 0.030), with a consistent direction of effect across cell types. As CTBS is lysosomal, lower extracellular CTBS could reflect reduced lysosomal release or reduced cell injury, which these data cannot distinguish without viability measurements. In addition, we show evidence that spaceflight-mediated changes in extracellular proteins are cell-type-specific.

KMP-mediated downregulation of TFRC, and mitigation of cell injury and death, which would reduce release of CTBS given spaceflight, is consistent with prior reports. KMP downregulates TFRC expression in injured lung epithelium, also reducing its stability, which can mitigate ferroptosis^49,59^. Ferroptosis is an iron-dependent form of cell death driven by lipid peroxide accumulation in cell membranes^60^ with TFRC reflective of a cell’s iron status or its demands^46^, and our data suggest that other ferroptosis proteins like HMOX1 may be downregulated by KMP, albeit nonsignificant after multiple testing. Beyond its action on cell injury, perhaps mediated by ferroptosis that could explain reduced CTBS release, others found that KMP antagonizes caspase activity and prevents stress-induced cell death^61^. Another group found it to alleviate mitochondrial damage mediated by reactive oxygen species in organoids that can promote cell death^62^.

KMP’s known association with cell stress-relevant pathways may explain the changes we observed in cell signaling pathways, such as IL-10 signaling, when we evaluated the interaction effect (**Supplemental Figure 7**). KMP improved muscle damage marker levels given cardiopulmonary burden, which suggests a role in oxygen utilization; we observed KMP downregulating analytes relevant to hypoxia in CD34+ cells^63^. While KMP inhibited glycolysis in esophageal squamous cell carcinoma studies^64^, our observation of upregulated glycolysis-relevant analytes in CD34+ cells when focusing on the 60 analytes that changed with spaceflight remains compatible with physiological adjustment of oxygen utilization. Beyond this, previous studies found KMP to be protective against pulmonary fibrosis, which we observed related proteins downregulated^65^.

Changes in supernatant proteins, given spaceflight, appear cell specific. This is similar to our prior observations in a secretome study of astronaut plasma upon deconvolving the results, where we observed distinct differential expression patterns across PBMCs, dendritic cells, monocytes, natural killer cells, B cells, and T cells^4^. While the sample size of non-PBMCs in this study was more limited, we saw distinct signals in different cells after correcting for multiple testing.

While some upregulated proteins in the extracellular fluid are known to be secreted, many are typically known to be limited to the cell, including the lysosome as with CTBS. However, lysosomal enzymes can also be exocytosed through calcium-dependent membrane repair mechanisms or mis-sorted^66,67^. CTBS increased with spaceflight in untreated samples (meta log2FC 0.57) and this increase was smaller with KMP (interaction log2FC −0.50). These results are compatible with, but do not test, an antioxidant or cytoprotective action of KMP. They also suggest that cell injury secondary to spaceflight complicates studying its effect on the secretome, since spaceflight is known to influence apoptosis^68^. Extracellular CTBS could mark lysosomal stress or loss of lysosomal membrane integrity, with release reflecting cell injury. Thus, lower extracellular CTBS abundance in KMP-treated flight samples is consistent with altered lysosomal or inflammatory responses, but its relationship to cellular injury requires orthogonal validation.

Our study had several important limitations. First, testing many analytes reduces power due to multiple testing correction, which reduces the risk of false positives while increasing false negative risk. This multiple-testing burden could have contributed to identifying fewer analytes that significantly changed with spaceflight, limiting overlap of hits across cell types, as we saw with our meta-analysis. While KMP’s effect on CTBS is biologically plausible and supported by our data, and our TFRC and pathway findings have precedent in the literature, additional analyses could improve confidence.

No analytes met the multiple-testing threshold in HEP cultures under the conditions tested; this does not exclude smaller or later responses. Given that our study was a ∼3.5-day mission and that HEP cultures were maintained as flight-compatible *ex vivo* erythroid progenitor cultures, longer-duration and multi-omic studies will be needed to determine whether erythroid progenitor stress-response programs emerge at later time points or under different culture conditions.

Beyond the multiple-testing burden, we focused on the secretome, which lies downstream of multiple biological processes, including transcription and translation. While some of our gene-set enrichment results and significant supernatant changes have precedent in the literature and are biologically plausible, suggesting a bridge between the secretome and more proximal mechanisms, these results underscore the complexity inherent in a spaceflight response. Cell-specific studies can control complexity and enable easier exploration of countermeasure effect. Yet, organisms like humans are multicellular and dynamic intercellular communication underlies biology. Further exploration of the spaceflight response across multiple omics modalities in a single study would be valuable for validation and further exploration.

We used imputed values for analytes that were beyond nELISA detection limits, rounding to the nearest LOD in these cases. While our inclusion criteria aimed to limit the impact of such changes by focusing on analytes with a greater proportion within the LOD, this could reduce the variance in the distribution of analyte values, increasing the risk of a false positive. To address this concern, we visualized our key hits to further evaluate our results (**Figure 5**).

We did not obtain sample viability after the experiments. The presence of typically lysosomal proteins in the supernatant could suggest cell injury or death, which could bias our results. In PBMCs, spaceflight was associated with higher supernatant levels of cytosolic proteins that are released on membrane damage, including MDH1 (log2FC 1.06), GAPDH (0.91), MIF (0.69) and ENO2 (0.44; all FDR ≤ 0.05; Supplemental Table 5), together with CTBS (0.58). The KMP × spaceflight interaction estimates for MDH1, TXN and MIF had the same sign as that for CTBS (meta-analysis betas −0.34, −0.19 and −0.13, compared with −0.50 for CTBS), although only CTBS met the FDR threshold (Supplemental Table 26). The CTBS interaction may therefore partly reflect reduced release of intracellular contents from KMP-treated flight samples, and not only a CTBS-specific effect. Future studies should measure viability directly.

Future work incorporating orthogonal protein validation, direct pathway activity assays, and longer-duration flight or analog models will be needed to confirm whether KMP-mediated CTBS modulation translates into functional attenuation of spaceflight-associated inflammation. Future work could also more holistically explore changes known to be associated with spaceflight, such as oxidative stress^4^, that could represent targets of antioxidant KMP treatment, including mitochondrial injury that occurs in multiple tissue types^19,69^, further determining if KMP represents a means of improving cellular resilience.

## Methods

### Human biospecimens

Human PBMC samples and progenitor-cell cultures were obtained from consented participants, approved donor-cell sources, or collaborator-provided de-identified biospecimens under applicable human-subjects and biospecimen-use protocols. CD34+ cultures included cord blood-derived and mobilized peripheral blood-derived preparations, with source and donor-code mappings tracked in sample metadata.

Human erythroid progenitor (HEP) cultures were provided by Emile van den Akker/Sanquin as cryopreserved human erythroblast/erythroid progenitor cultures derived from adult mobilized hematopoietic progenitors. Samples were de-identified before downstream experimental handling and analysis. Mission, cohort, cell type, treatment, location, plate, and well identifiers were tracked in curated sample metadata.

### Cell culture models

The study included PBMCs, CD34+ hematopoietic progenitor cultures, and human erythroid progenitor (HEP) cultures. K562 and HEK293 parental cells were obtained from ATCC. K562/HEK293 derivatives were generated in the Mason Lab by lentiviral transduction and antibiotic selection, then expanded as stable polyclonal pools before flight-compatible preparation. Primary and progenitor-cell cultures were analyzed according to cell-source labels in the sample table.

### Cell seeding, culture vessels, and media

Flight-compatible samples were prepared primarily in 1.5 mL tube-based cultures, with sample-specific culture formats recorded in pre-flight preparation records. Several cell-line cultures were seeded at 5 x 10^5^ cells in 1 mL medium; primary-cell cultures were seeded according to available cell number and source-specific preparation records.

Media were selected by cell type and flight compatibility. PBMCs and blood-lineage cell-line cultures were maintained in CO2-independent medium supplemented with GlutaMAX, fetal bovine serum, and penicillin-streptomycin where indicated. CD34+ progenitor cultures were maintained in CO2-independent medium supplemented with CD34+ expansion or erythroid-support supplements according to source- and sample-specific preparation records. HEP cultures were maintained in CO2-independent base medium supplemented with erythroid-support media/supplement according to the source-laboratory protocol.

### Kaempferol treatment

Kaempferol (KMP; Sigma-Aldrich K0133, CAS 520-18-3; Otsuka-provided reagent) was prepared in DMSO and diluted to a 4 mM working solution before launch. KMP-treated cultures received KMP at a final concentration of 4 μM, with DMSO vehicle controls included where represented by the experiment-specific sample metadata. This dose was within the micromolar range previously reported to reduce ROS formation without significantly affecting cellular viability^70^.

### Cell culture experimental design

Cells were prepared as paired flight and ground-control cultures for our cell-culture experiment, which lasted roughly 3.5 days. Flight and ground-control cultures followed the same experimental protocol and timeline. Treatment groups included untreated control and KMP.

Flight samples were processed at the University of Southern California in the laboratory of Dr. Sheng Li before payload handoff to SpaceX 48 h before launch. Room-temperature cultures were started about 2 h before handoff. Synchronized ground-control cultures were maintained at the Embry-Riddle Aeronautical University Omics Lab for Health and Human Performance in Dr. Amber Paul’s laboratory. Both flight and ground-control cultures were maintained at ambient temperature without CO2 control.

After splashdown and sample return, conditioned media/supernatants and cell pellets were separated within approximately 3-4 h. Clarified supernatants and corresponding cell pellets were stored at −80°C until downstream analysis, putting culture time at roughly 6 days, including 86.5 hours from launch to splashdown. Ground controls followed the same setup and schedule. We were unable to measure cell viability in matched flight and ground samples.

### Sample metadata curation

Sample metadata were curated across plate manifests, Nomic Bio result files, and plate maps. Metadata fields included mission/cohort, cell type, treatment compound, flight or ground location, plate barcode, well identifier, Nomic sample identifier, dilution, and QC status.

### nELISA secretome profiling

Cell-culture supernatants were arrayed into Nomic Bio nELISA-compatible plates and submitted frozen for profiling. Plate manifests recorded approximately 70 μL of culture supernatant per submitted well.

Soluble protein levels were measured using the nELISA assay (Nomic Bio) for high-throughput protein profiling, which quantifies at least 1000 proteins per well. Samples were sent to Nomic Bio (Montreal, Canada) for analysis with the Omni 1000 panel, using previously described protocols^71^. Of these 1000, 986 passed internal quality control. Briefly, the Nomic platform pre-assembles antibody pairs on spectrally encoded microparticles^72^, resulting in spatial separation between non-cognate antibodies, preventing reagent-driven cross-reactivity, and enabling multiplexing of >1000 immunoassays in parallel using flow cytometry. Standard curves were included for each protein, enabling quantification of pg/mL concentrations.

Nomic result files reported log_2_-transformed nELISA fluorescence intensity, normalized nELISA signal scaled to each sensor dynamic range, masked pg/mL values, and imputed pg/mL values. Recombinant protein standards were used for calibration, and sample dilution was accounted for in concentration estimates.

### Data curation

We evaluated all cell-specific cultures individually. We collapsed samples containing cord blood and peripheral blood mobilized CD34+ cells into one CD34+ cell type group. To focus on higher confidence analytes while improving detection of changes that occur in a single experimental group, we evaluated each analyte for the proportion of samples where it was beyond the limits of detection (LOD) by experimental condition. For example, we determined the proportion of samples within LOD for those exposed to spaceflight and not KMP, representing one of four experimental conditions for PBMCs. We retained only analytes within the LOD in all samples in at least one experimental condition, excluding other analytes, and log2-transformed pg/mL values to stabilize variance.

We had duplicate PBMC samples present in both plates, and we evaluated correlation between these samples to consider both sets in our modeling without inflating results using limma’s block correlation function^14^.

We then ran principal component analyses, evaluating the variance explained by all log_2_-transformed analytes per sample, focusing on analytes that were adequately within the LOD as described above. We checked for samples that did not cluster with the others. We removed one sample from the PBMC study set, representing crew identifier “HR1”, because its analyte values deviated meaningfully from other samples.

### Global effect evaluation

To evaluate the global effect of spaceflight and KMP on proteins in supernatant, we ran PERMANOVA and limma fry analyses on log_2_ transformed data^14,73^. We included a specimen’s mission origin and plate as covariates when available, stratifying by crew identifier for PBMCs since several crew member origin samples were exposed to multiple conditions. We also stratified by whether a sample was exposed to spaceflight or kaempferol, including an interaction term when both could be true. For PERMANOVA, we also computed a dispersion statistic and single-variable effects to evaluate for bias and the impact of single covariates.

### Single analyte effect evaluation in cell-type-specific cultures and their meta-analysis

To evaluate the effect of spaceflight and KMP on single-analyte differential extracellular abundance, we used limma to evaluate each log_2_ transformed analyte given experimental conditions. To evaluate for spaceflight effect, we first solely focused on samples that were not treated with KMP. We input imputed curated data, where any analytes that met inclusionary criteria with a value beyond the LOD had the pre-log_2_-transformed concentration rounded to the nearest LOD. Similarly to global effect evaluation, we used mission origin of specimen and plate as covariates for our models where relevant, stratifying by crew identifier for PBMCs, and modeled whether a compound was exposed to spaceflight or KMP, including an interaction term when both could be true. Following two-sided limma-based linear modeling, all p values were adjusted for multiple testing using the Benjamini-Hochberg method^15^. We emphasized only those results with a FDR ≤ 0.05.

To improve power and estimate a pooled effect of experimental variables across the cell types tested, we meta-analyzed cell-type specific culture results using inverse-variance weighting, focusing solely on analytes that passed inclusionary criteria in at least three of the five cell types, in three of three cell populations for the KMP all-analyte model, and in two of three cell populations for KMP effect when focusing on spaceflight hits.

We also computed heterogeneity across cell types using Cochran’s Q calculation, focusing on analytes with an I² value less than 25%, thus emphasizing analytes with consistent effects across cells.

Following this, we annotated each hit for its relative cellular location using UNIPROT^74^ and searched for papers linking each hit to spaceflight or inflammatory conditions in English-language literature.

### Gene-set enrichment analysis (GSEA)

GSEA was performed with the fgsea R package^75^, evaluating all analytes that passed quality control, alongside their statistics, against Molecular Signatures Database (MSigDB) datasets^76^, specifically the hallmark, C2 canonical, and C5 GO biological process datasets, requiring a minimal overlap of five analytes with a pathway for inclusion, with a maximum size of 500, on analytes ranked by the limma moderated t-statistic (cell-type analyses) or meta-analysis z-score (meta-analyses), against MSigDB v2026.1 collections, with Benjamini-Hochberg adjustment applied separately within each collection. All results were adjusted for multiple testing, with results with p_adj_ ≤ 0.25 considered for suggested involvement, using guidance provided by the Broad Institute^32^.

## Lead Contact

Further information and requests for resources and reagents can be directed to the Lead Contact, Christopher E. Mason.

## Materials Availability

This study did not generate a new broadly distributable reagent.

## Data and Code Availability

The raw data analyzed in this study, along with all code, is available on GitHub: https://github.com/juliandwillett/Kaempferol_Spaceflight_Secretome/.

## Author Contributions

J.D.S.W. performed the data analysis, statistical analysis, biological interpretation, and wrote the original draft. J.K. designed the study, contributed to data generation, and revised the manuscript. J.K., J.W.H., P.C., C.M.C., N.S., A.B., M.V., J.B., J.B., and J.P. handled the samples. F.G., P.H., E.V.D.A., and A.Z. provided cells for the study. S.L., H.B.T., Q.Z., and A.M.P. provided laboratory space. M.B. and C.H. reviewed the literature to help annotate the protein hits. C.M. provided guidance on data analysis. R.C. coordinated the collaboration with Nomic Bio, mediated by N.R. Y.I., A.G.K., and A.B. helped interpret our findings with kaempferol biological activity. M.R. helped coordinate flying the specimens on the SpaceX mission. C.E.M. supervised the study. All authors reviewed the manuscript and provided comments.

## AI Disclosure

We used ChatGPT from OpenAI to refine code and improve readability of this manuscript. All output was reviewed, verified and edited by the authors.

## Ethics

This study complies with all relevant ethical regulations. The use of human peripheral blood mononuclear cells (PBMCs) and CD34+ hematopoietic progenitor cells was approved by Institutional Review Board. Written informed consent was obtained from all donors. CD34+ cells came from cord blood and from mobilized peripheral blood under manufacturer donor consent and ethical approval. Human erythroid progenitor (HEP) cultures were provided by Sanquin Research (Amsterdam, the Netherlands). All Sanquin experimental protocols were approved by Stichting Sanquin Bloedbank, Department of Research, and the Sanquin Ethical Advisory Board. Written informed consent was given by all donors in accordance with the Declaration of Helsinki and the Dutch national and Sanquin internal ethics boards. All biospecimens were de-identified before experimental handling and analysis, and investigators had no access to donor-identifying information. K562 and HEK293 cells were obtained from ATCC and did not require ethical approval. No animals were used in this study.

