## Supplemental Figures and Table Legends for "Kaempferol modulates cell-type-specific extracellular protein responses to spaceflight, including reduced extracellular CTBS"

**Supplemental Table 1.** Numbers of samples treated or not treated with KMP by flight condition, including replicates.

| **PBMC** | | Ground | Flight |
| --- | --- | --- | --- |
| | Control | 12 | 12 |
| | KMP | 12 | 12 |
| **CD34+** | | Ground | Flight |
| | Control | 7 | 7 |
| | KMP | 4 | 4 |
| **HEP** | | Ground | Flight |
| | Control | 4 | 2 |
| | KMP | 4 | 2 |
| **K562** | | Ground | Flight |
| | Control | 3 | 2 |
| | KMP | 1 | 0 |
| **HEK293** | | Ground | Flight |
| | Control | 2 | 2 |
| | KMP | 0 | 0 |

A. PBMC

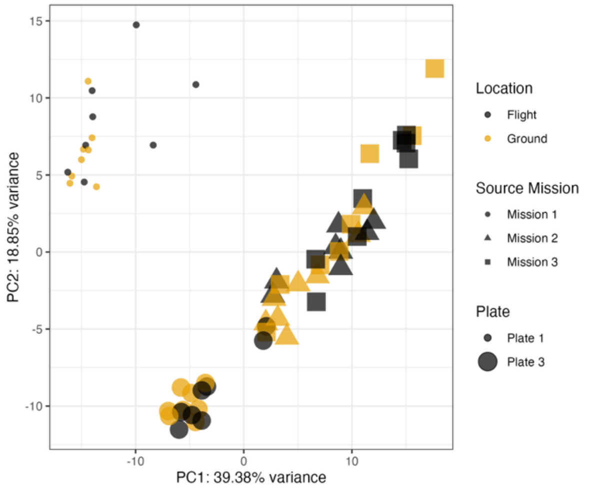

B. CD34

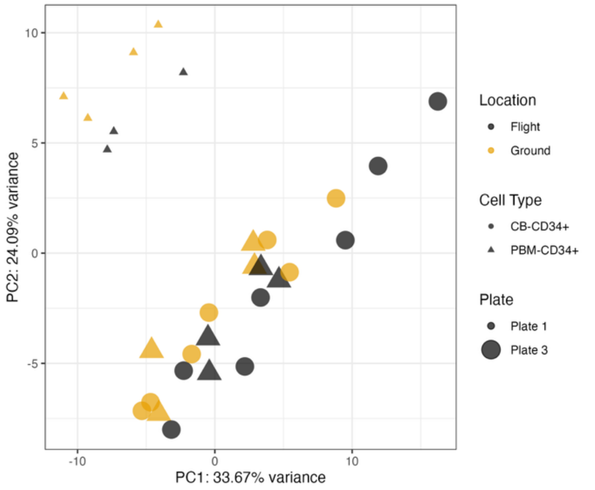

C. HEP

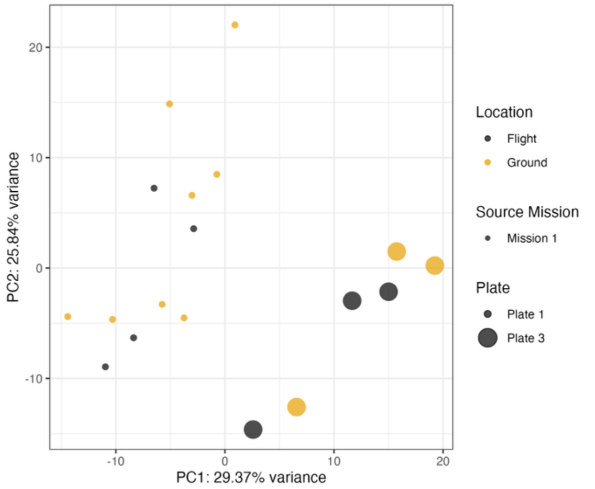

D. K562

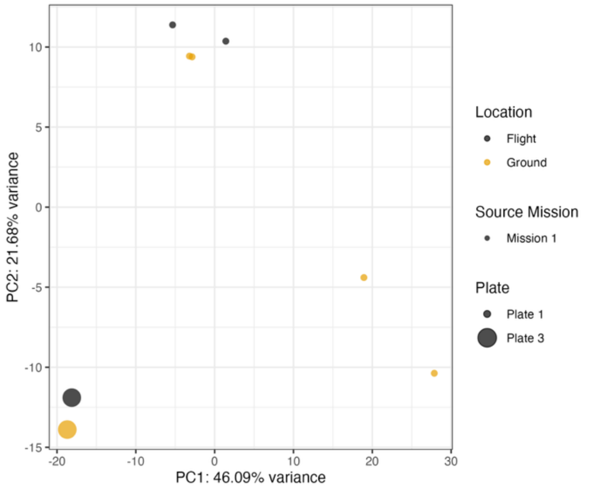

E. HEK

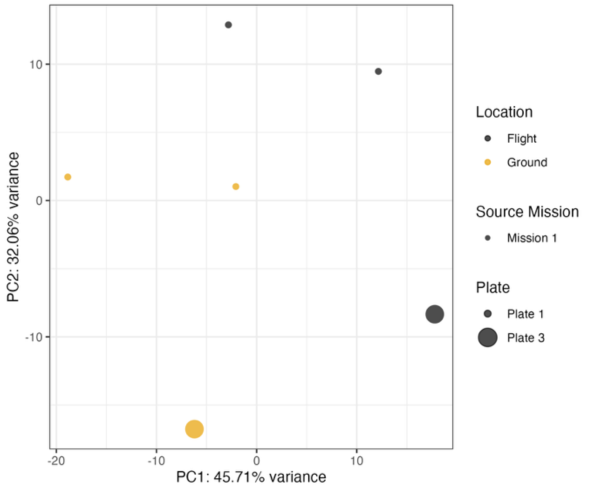

F. All cells

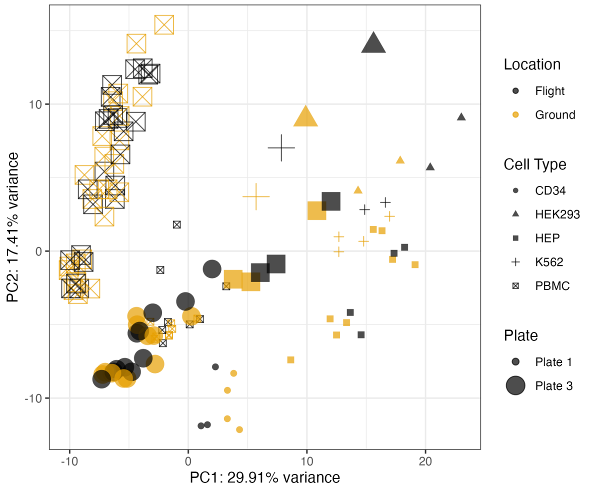

**Supplemental Figure 1.** Principal component plots for each cell-type specific population (A-E) and all considered together (F), using $log_2$ transformed values for analytes meeting inclusion criteria, rounding values to the limit of detection if beyond.

**Supplemental Table 2.** The distribution of analytes that passed inclusion criteria for our study, thus within limits of detection in all samples in one experimental group. Experimental groups were defined by the combination of exposure to spaceflight and KMP. We also report the analyte count defined in at least 50% of specimens.

| Cell Population | Analytes in Assay | Analytes defined in all samples of an experimental group | Analytes also defined across at least 50% of all specimens |
| --- | --- | --- | --- |
| PBMC | 986 | 266 | 243 (91.4%) |
| CD34 | 986 | 124 | 124 (100%) |
| HEP | 986 | 334 | 332 (99.4%) |
| K562 | 986 | 580 | 508 (87.6%) |
| HEK293 | 986 | 381 | 381 (100%) |

**Supplemental Table 3.** Results of our study contrasted to the results in SOMA for cell-type specific and organism-level transcriptomic, proteomic, and exosomic changes with relative cellular location and literature annotation of each analyte.

**Supplemental Table 4.** Variance explained ($R^2$) and significance of each covariate in predicting global changes in the secretome by cell type and meta-analysis. FDR was calculated using the Benjamini-Hochberg method.

| Cell Type | Effect | $R^2$ | P value | FDR |
| --- | --- | --- | --- | --- |
| **PBMC** | Location | 0.0226 | 2.00E-04 | 7.33E-04 |
| **PBMC** | Mission | 0.4091 | 1.00E-04 | 5.50E-04 |
| **PBMC** | Plate | 0.0956 | 1.00E-04 | 5.50E-04 |
| **PBMC** | Treatment | 0.0025 | 0.515 | 0.63 |
| **CD34** | Location | 0.0816 | 0.124 | 0.272 |
| **CD34** | Treatment | 0.0875 | 0.102 | 0.272 |
| **HEP** | Location | 0.0859 | 0.404 | 0.63 |
| **HEP** | Treatment | 0.0297 | 0.821 | 0.821 |
| **K562** | Location | 0.1931 | 0.433 | 0.63 |
| **K562** | Treatment | 0.183 | 0.467 | 0.63 |
| **HEK293** | Location | 0.3826 | 0.667 | 0.733 |
| **Meta across cells** | Location | 0.0859 | 0.00446 | 0.00892 |
| **Meta across cells** | Mission | 0.4091 | NA | NA |
| **Meta across cells** | Plate | 0.0956 | NA | NA |
| **Meta across cells** | Treatment | 0.0586 | 0.453 | 0.453 |

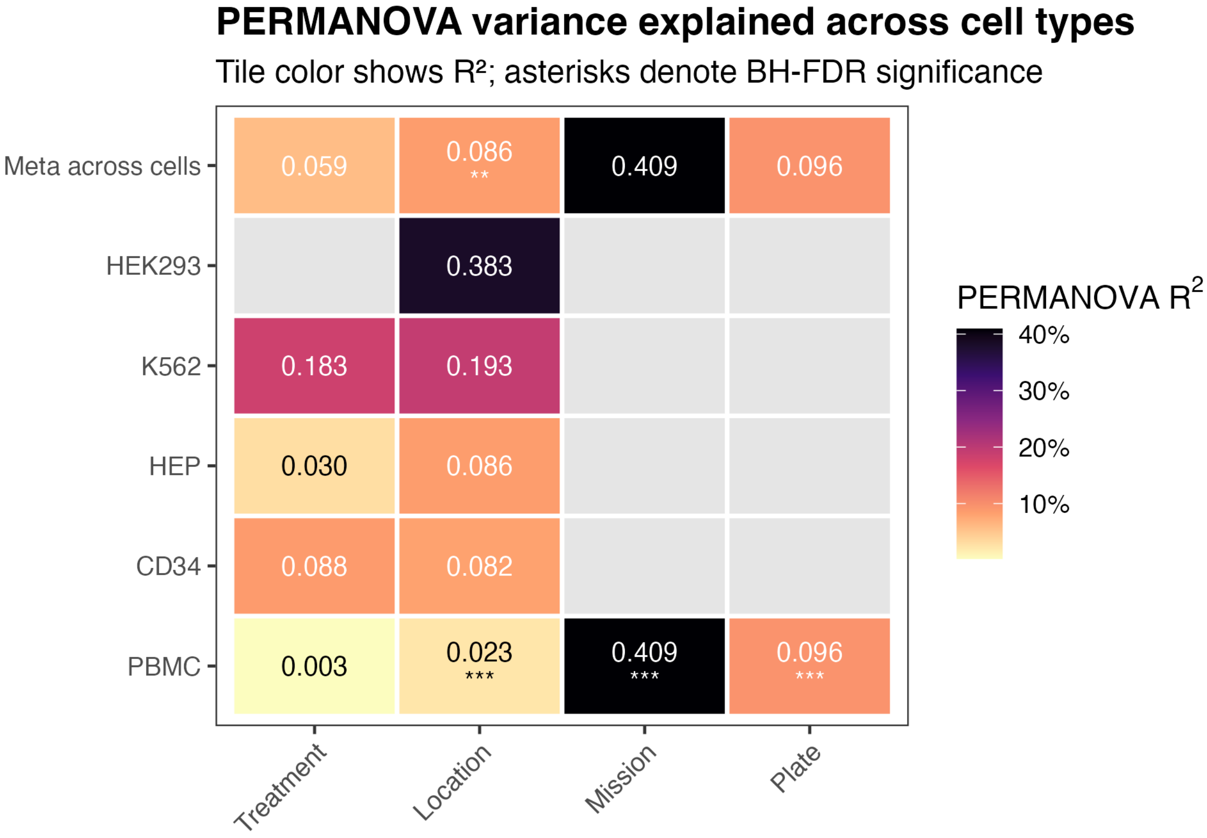

**Supplemental Figure 2.** Variance in global secretome changes explained by each covariate after $\log_2$ transformation of all analyte values. Grey indicates not tested or not estimable. Asterisks indicate significance of the covariate in the model after correcting for multiple testing using the Benjamini-Hochberg procedure.

**Supplemental Table 5.** All statistics for single analytes measured in PBMCs from specimens not treated with kaempferol, comparing samples exposed to spaceflight and not.

A. PBMC Location-Based Hits for Samples Untreated by KMP

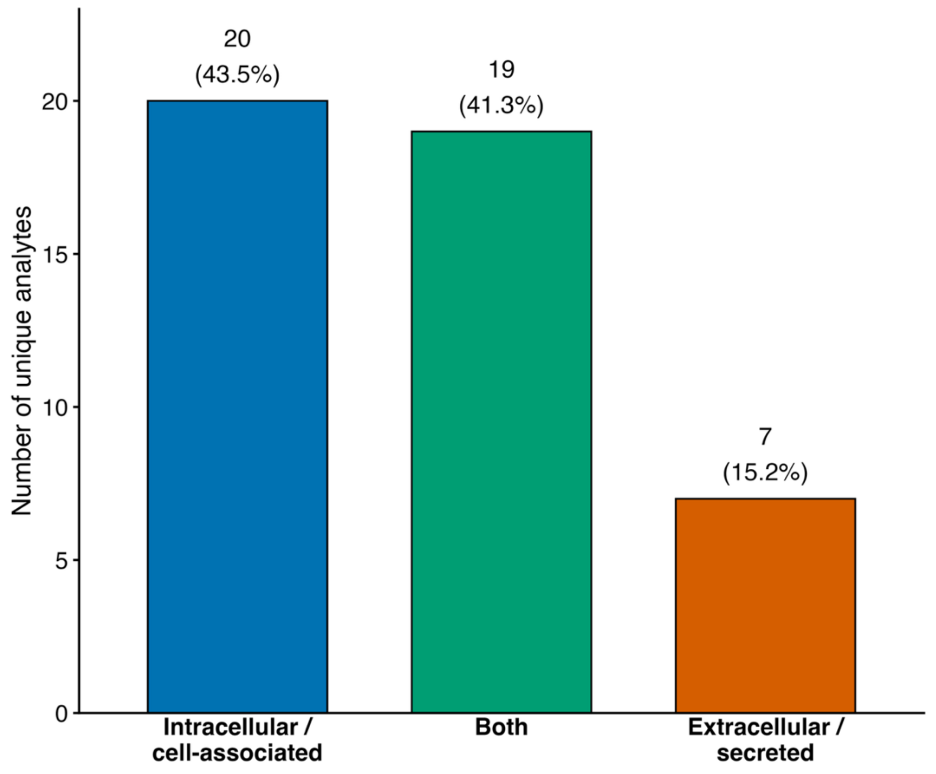

B. CD34 Location-Based Hits for Samples Untreated by KMP

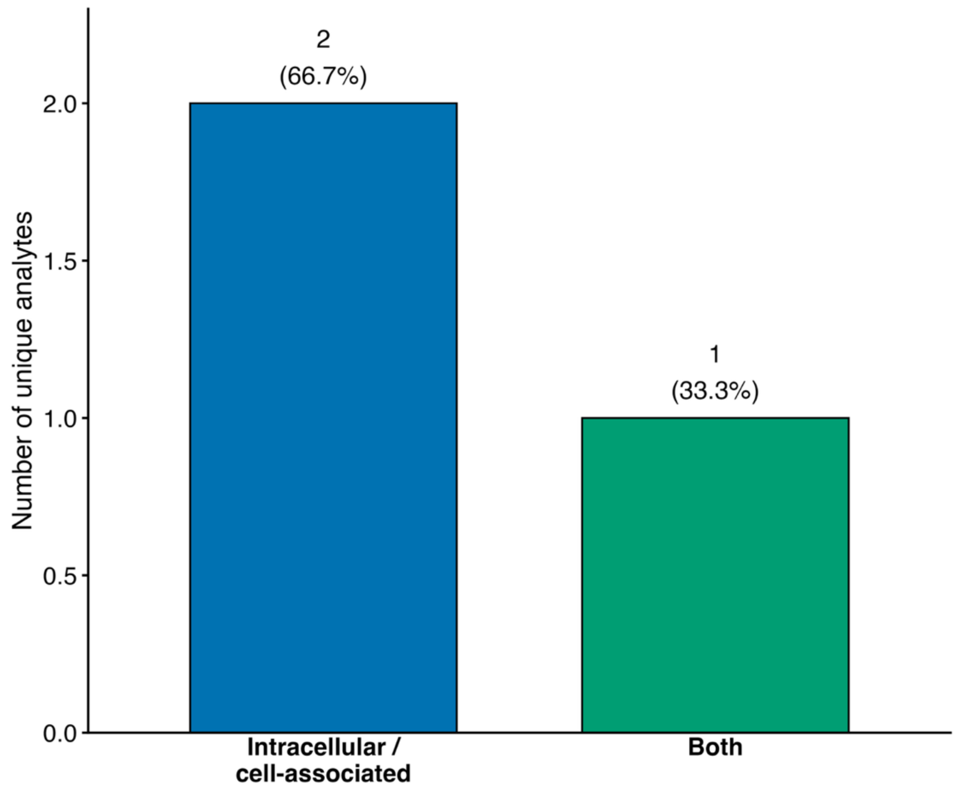

C. Meta-Analysis Location-Based Hits for Samples Untreated by KMP

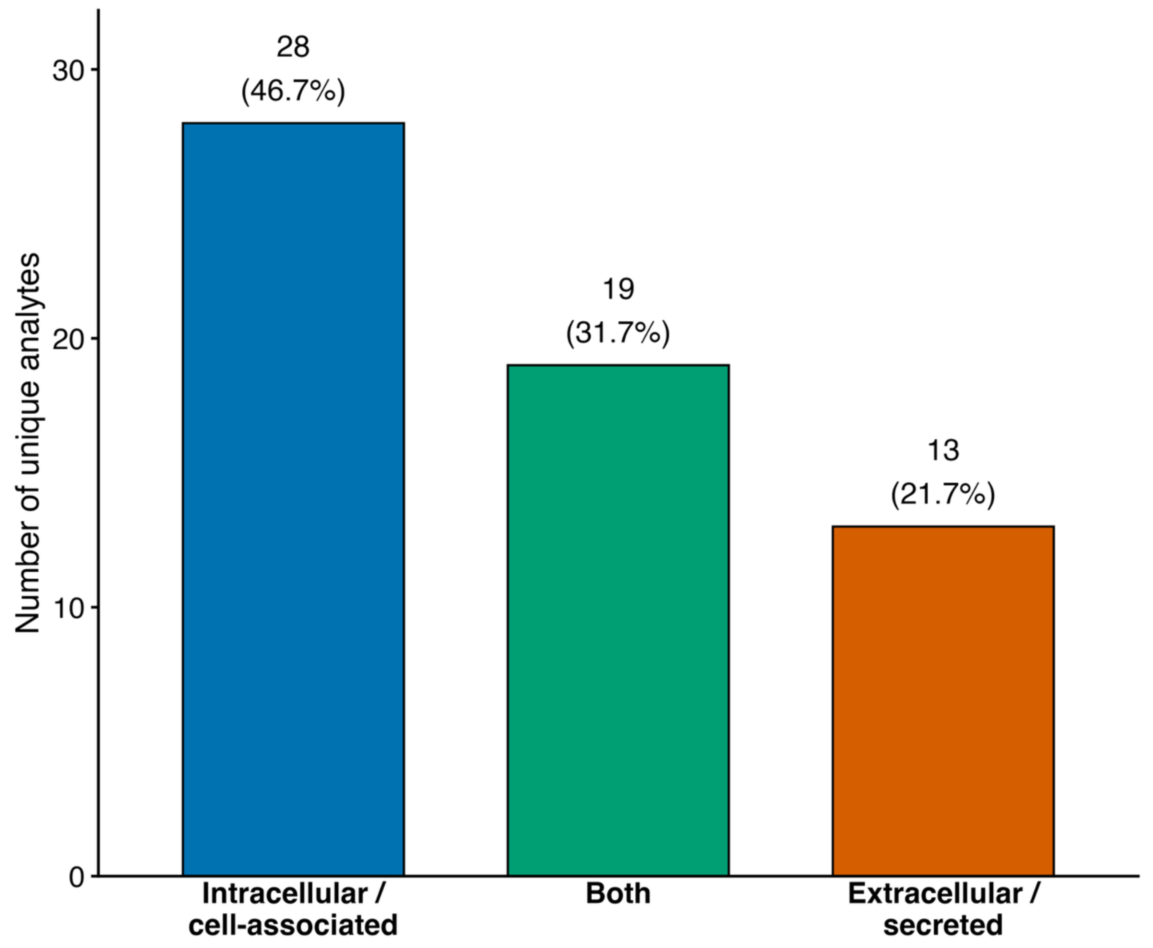

**Supplemental Figure 3.** Cellular location of significant (A,C; FDR $\leq$ 0.05) and suggestive (B; FDR $\leq$ 0.10) signals by studied cell population.

**Supplemental Table 6.** All statistics for single analytes measured in CD34+ cells from specimens not treated with kaempferol, comparing samples exposed to spaceflight and not.

**Supplemental Table 7.** All statistics for single analytes measured in HEP cultures from specimens not treated with kaempferol, comparing samples exposed to spaceflight and not.

A. HEP

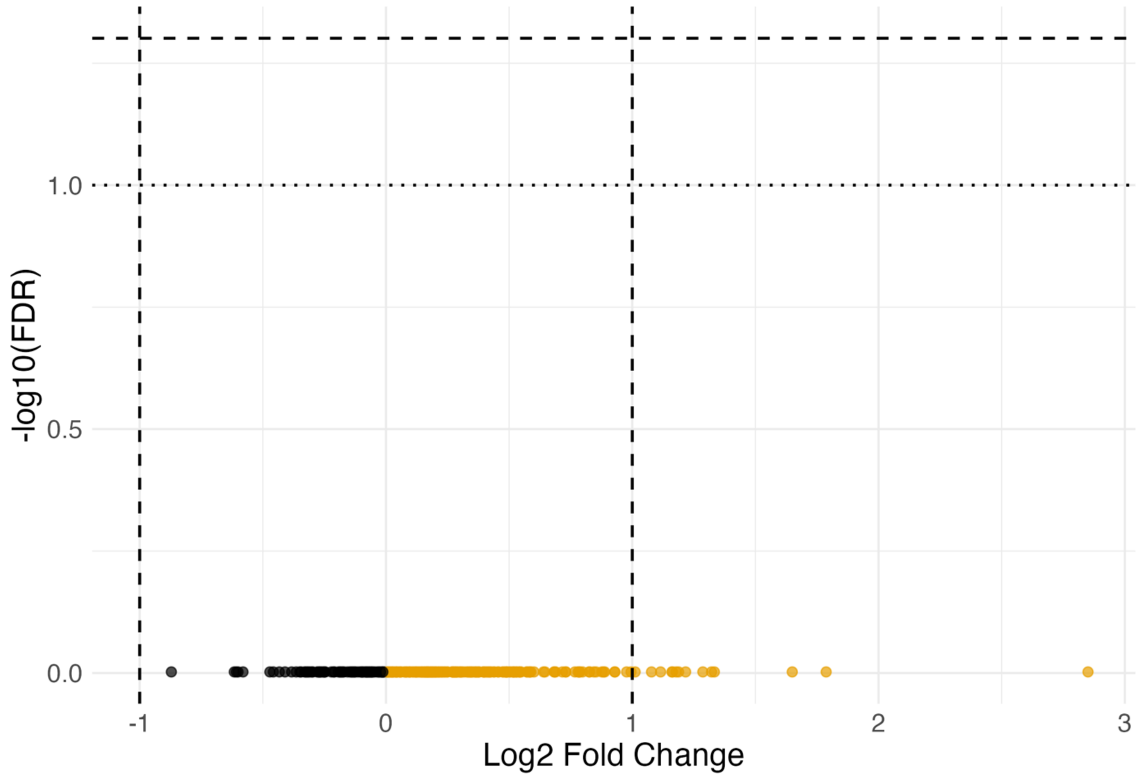

B. HEK293

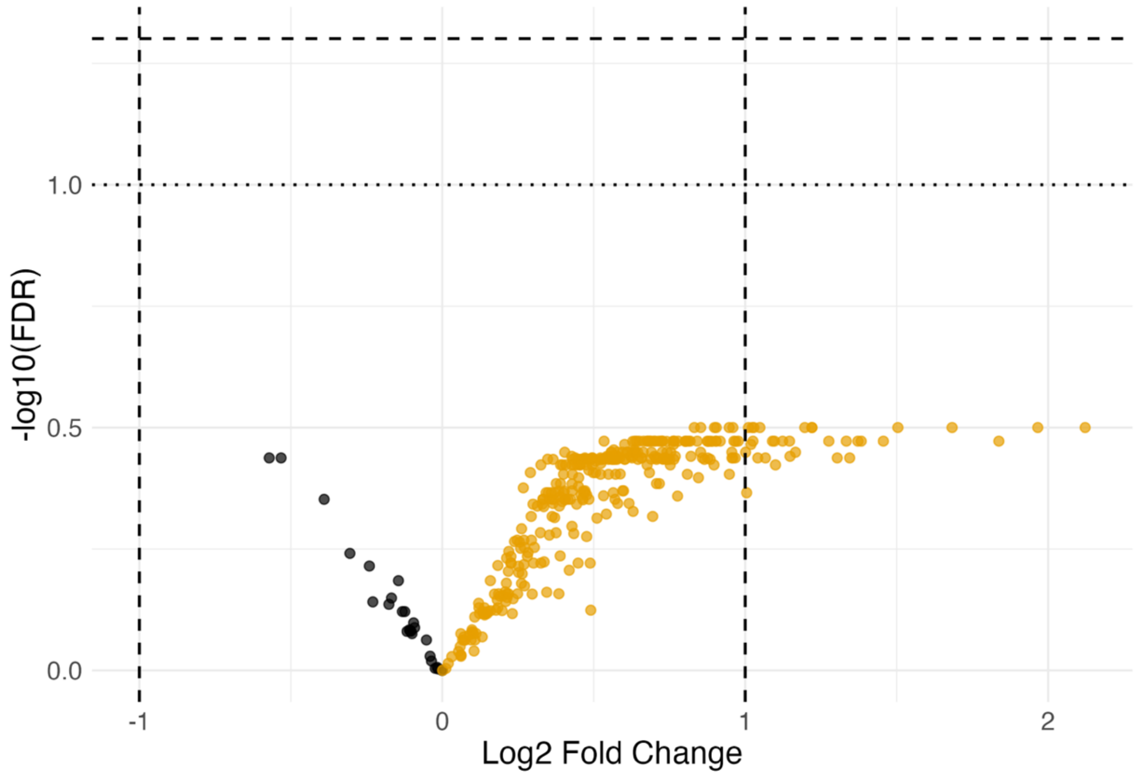

**Supplemental Figure 4.** Secretome changes in HEP cultures and HEK293 cells with spaceflight, in specimens not treated with KMP.

**Supplemental Table 8.** All statistics for single analytes measured in K562 cells from specimens not treated with kaempferol, comparing samples exposed to spaceflight and not.

**Supplemental Table 9.** All statistics for single analytes measured in HEK293 cells from specimens not treated with kaempferol, comparing samples exposed to spaceflight and not.

**Supplemental Table 10.** All statistics for single analytes measured in meta-analyzed cell results from specimens not treated with kaempferol, comparing samples exposed to spaceflight and not. The Q column represents Cochran’s Q, df represents the number of cell types tested minus one, I2 represents a conversion of Cochran’s Q to a percentage.

**Supplemental Table 11.** Gene-set enrichment analysis results for PBMCs unexposed to kaempferol, given the effect of spaceflight.

**Supplemental Table 12.** Gene-set enrichment analysis results for CD34+ cells unexposed to kaempferol, given the effect of spaceflight.

**Supplemental Table 13.** Gene-set enrichment analysis results for HEP cultures unexposed to kaempferol, given the effect of spaceflight.

**Supplemental Table 14.** Gene-set enrichment analysis results for K562 cells unexposed to kaempferol, given the effect of spaceflight.

**Supplemental Table 15.** Gene-set enrichment analysis results for HEK293 cells unexposed to kaempferol, given the effect of spaceflight.

**Supplemental Table 16.** Gene-set enrichment analysis results for meta-analysis of cell-type specific aliquots unexposed to kaempferol, given the effect of spaceflight.

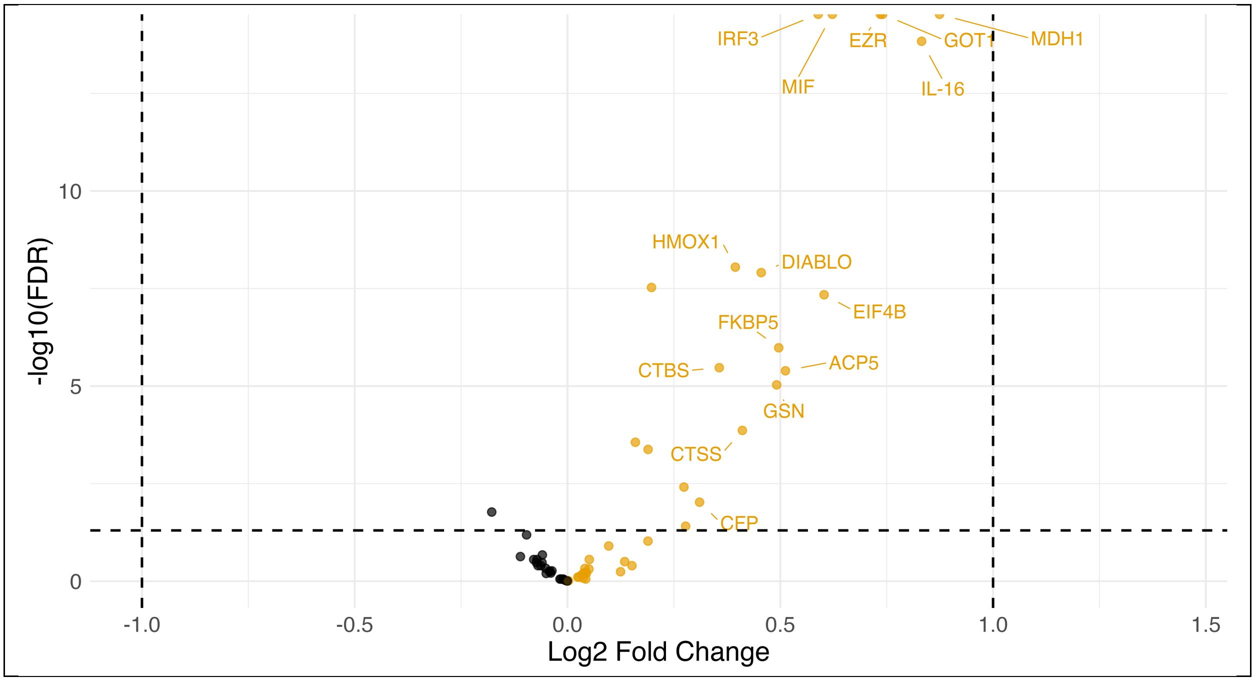

**Supplemental Figure 5.** Differentially expressed analytes given the effect of spaceflight for meta-analyzed data, including samples treated with KMP.

### A. CD34 KMP Effect

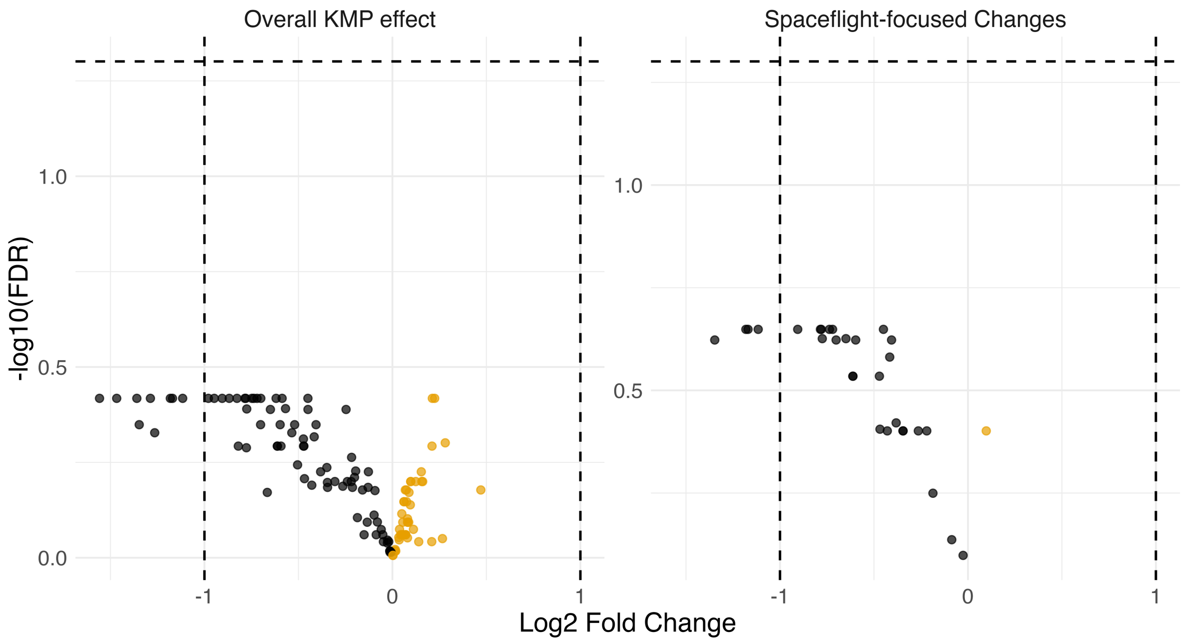

### B. CD34 Interaction Effect

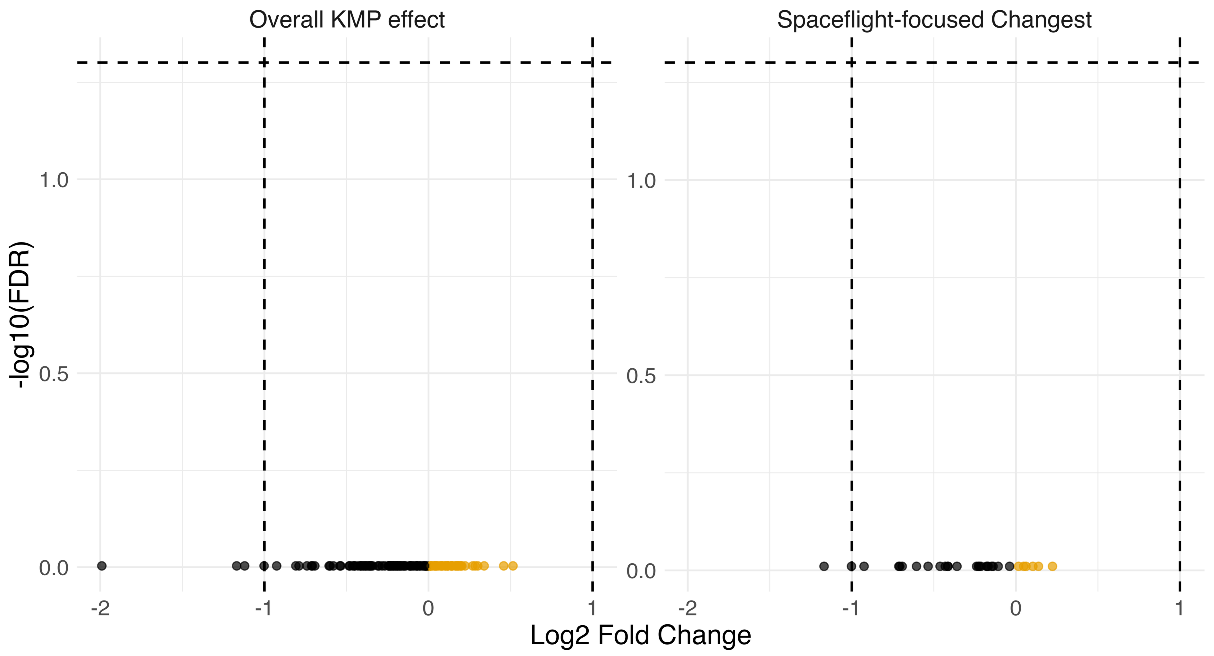

C. HEP KMP Effect

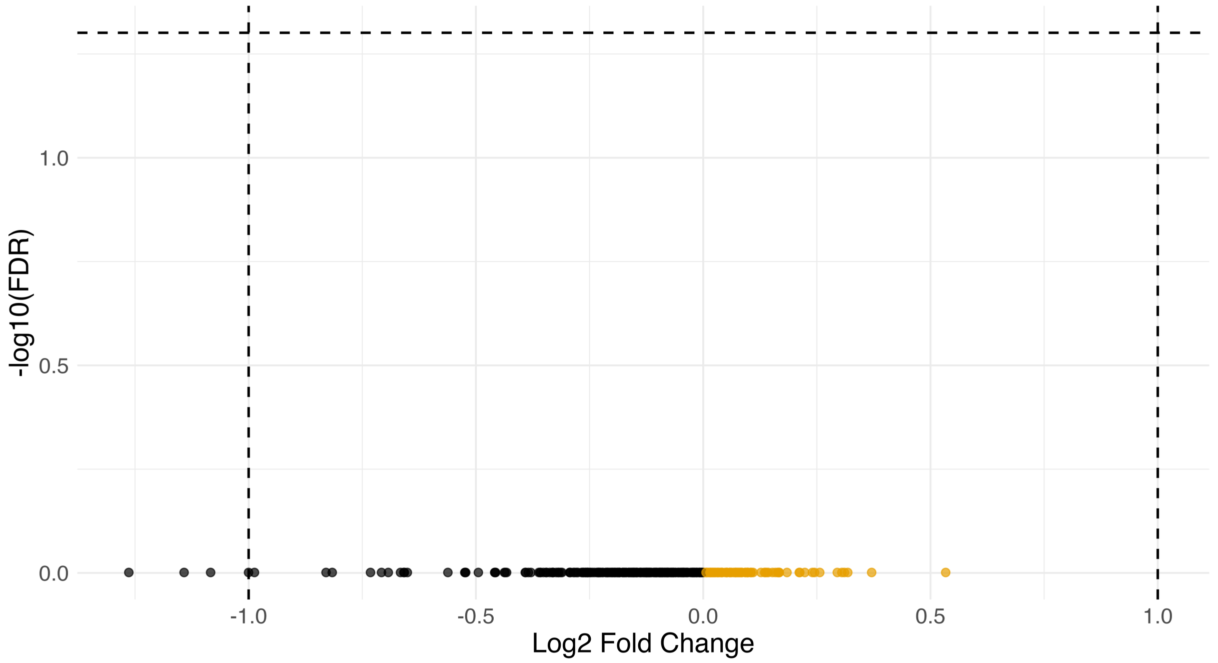

D. HEP Interaction Effect

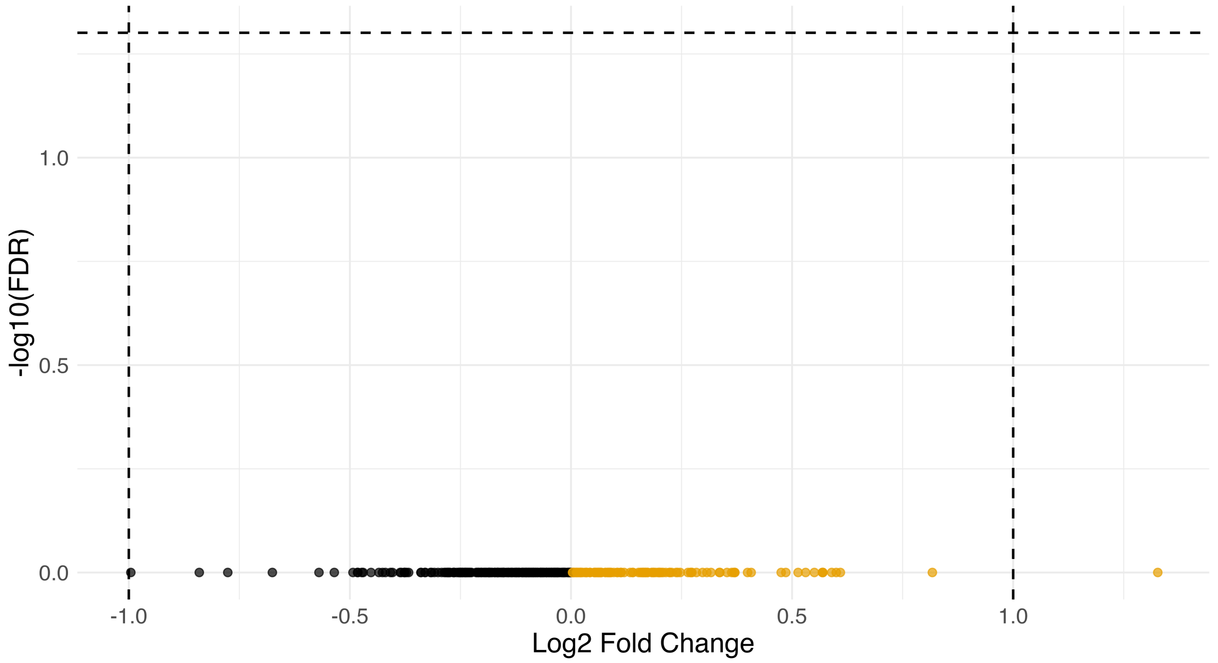

**Supplemental Figure 6.** Kaempferol treatment and treatment-location interaction volcano plots for CD34+ cells and HEP cultures. P-values were adjusted using the Benjamini-Hochberg method.

### A. PBMC Interaction Effect without Focusing on Spaceflight Changes

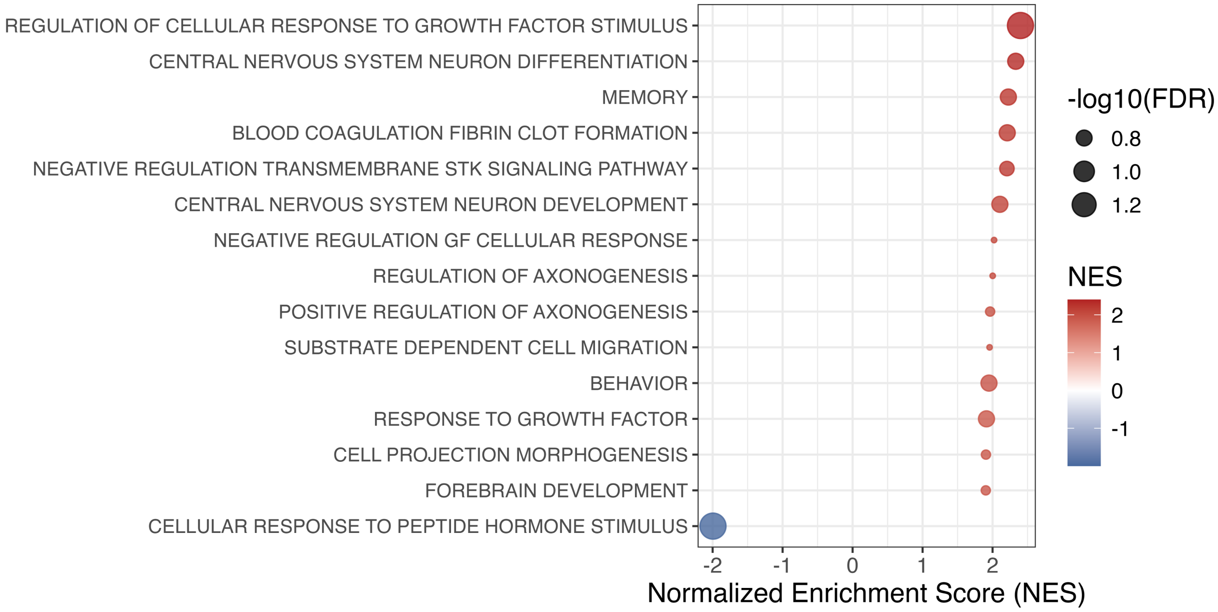

### B. CD34 KMP Effect without Focusing on Spaceflight Changes

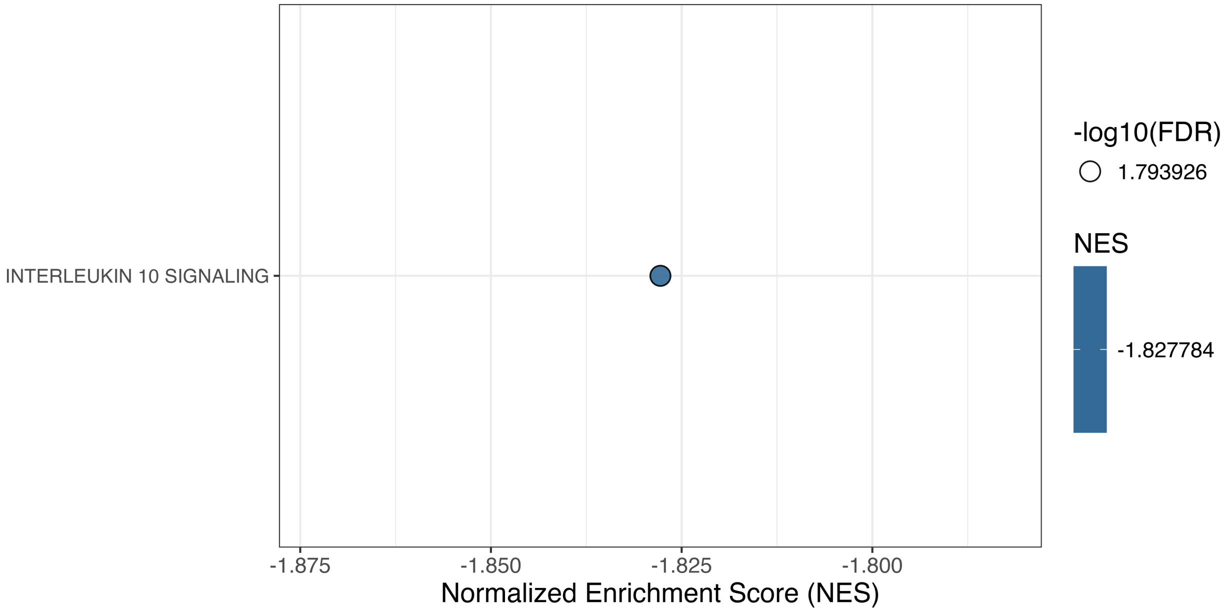

### C. CD34 Interaction Effect without Focusing on Spaceflight Changes

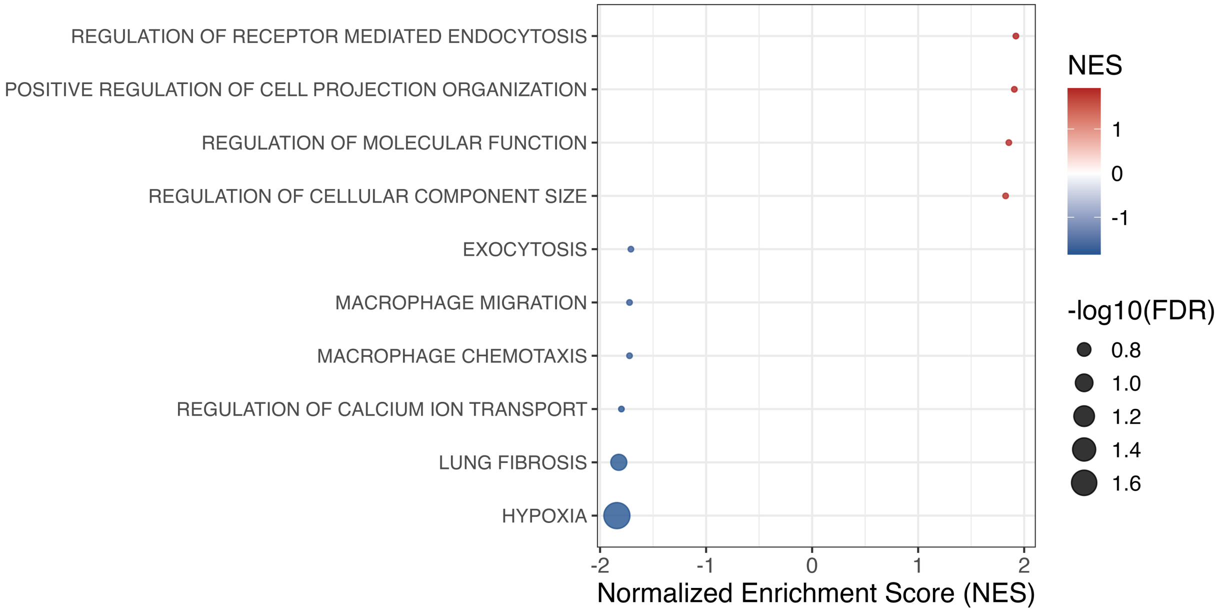

### D. CD34 Interaction Effect, Focusing on Spaceflight Changes

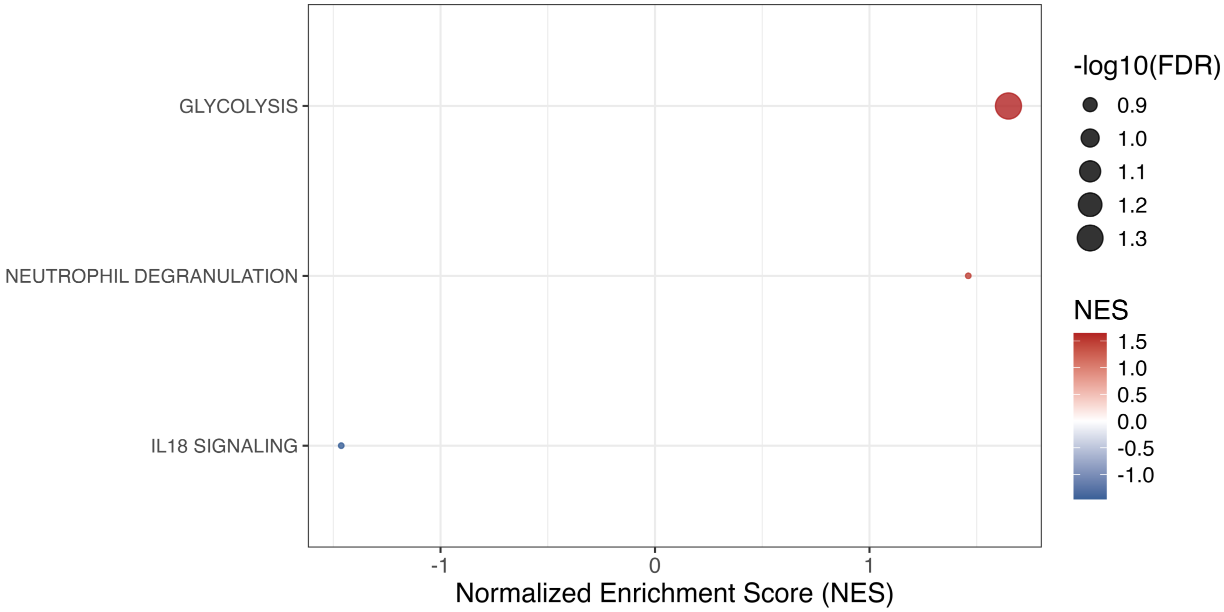

E. HEP Interaction Effect without Focusing on Spaceflight Changes

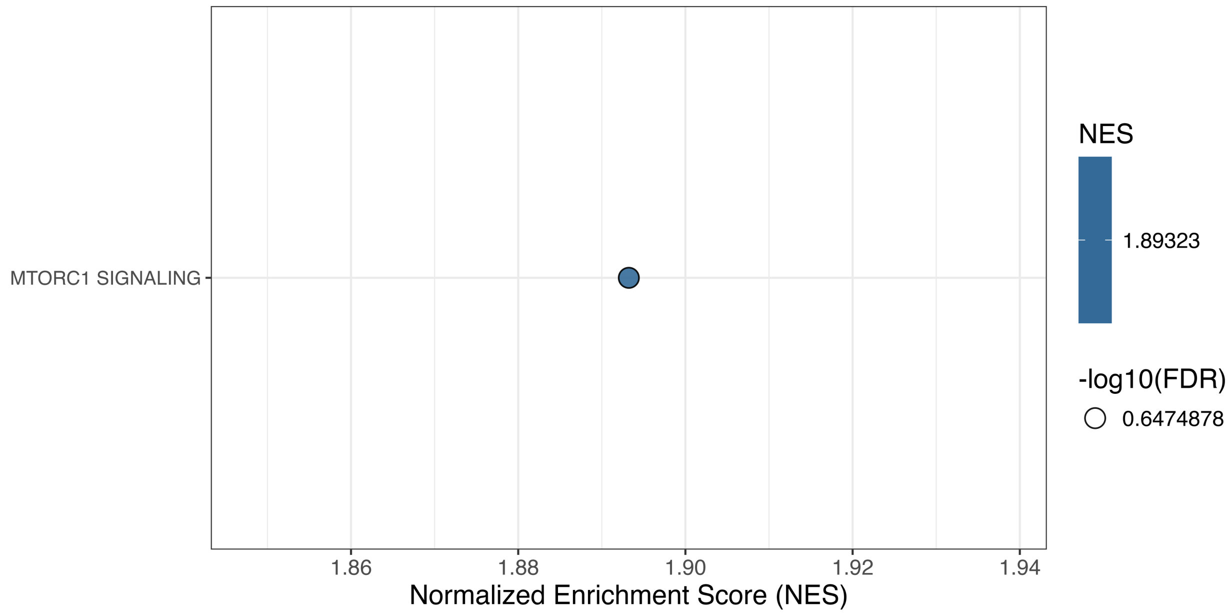

F. Meta-Analysis Interaction Effect, Focusing on Spaceflight Changes

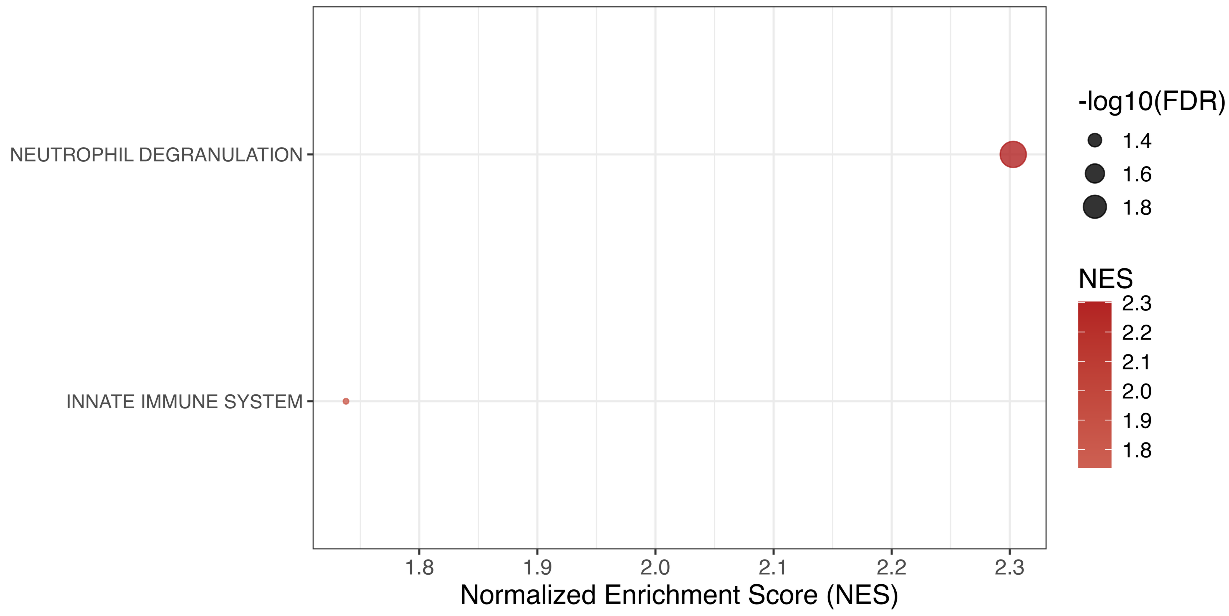

**Supplemental Figure 7.** Gene-set enrichment analysis results for sample cohort including those treated with and without kaempferol, focusing on multiple-testing corrected significant results (adjusted p-value $\leq 0.25$, per Broad Institute guidance) in the hallmark, canonical, and GO BP pathways. Sample effects that were not significant after correcting for multiple testing, such as kaempferol effect when looking at analytes that changed with spaceflight, are not shown.

**Supplemental Table 17.** Gene-set enrichment analysis results for PBMCs exposed and unexposed to kaempferol, studying the effect of the interaction between KMP and spaceflight without focusing on analytes that change with spaceflight.

**Supplemental Table 18.** Gene-set enrichment analysis results for CD34+ cells exposed and unexposed to kaempferol, studying the effect of KMP without focusing on analytes that change with spaceflight.

**Supplemental Table 19.** Gene-set enrichment analysis results for CD34+ cells exposed and unexposed to kaempferol, studying the interaction between KMP and spaceflight without focusing on analytes that change with spaceflight.

**Supplemental Table 20.** Gene-set enrichment analysis results for CD34+ cells exposed and unexposed to kaempferol, studying the interaction between KMP and spaceflight, focusing on analytes that change with spaceflight.

**Supplemental Table 21.** Gene-set enrichment analysis results for HEP cultures exposed and unexposed to kaempferol, studying the interaction between KMP and spaceflight without focusing on analytes that change with spaceflight.

**Supplemental Table 22.** Gene-set enrichment analysis results for meta-analysis of cells exposed and unexposed to kaempferol, studying the interaction between KMP and spaceflight, focusing on analytes that change with spaceflight.

A. TFRC results.

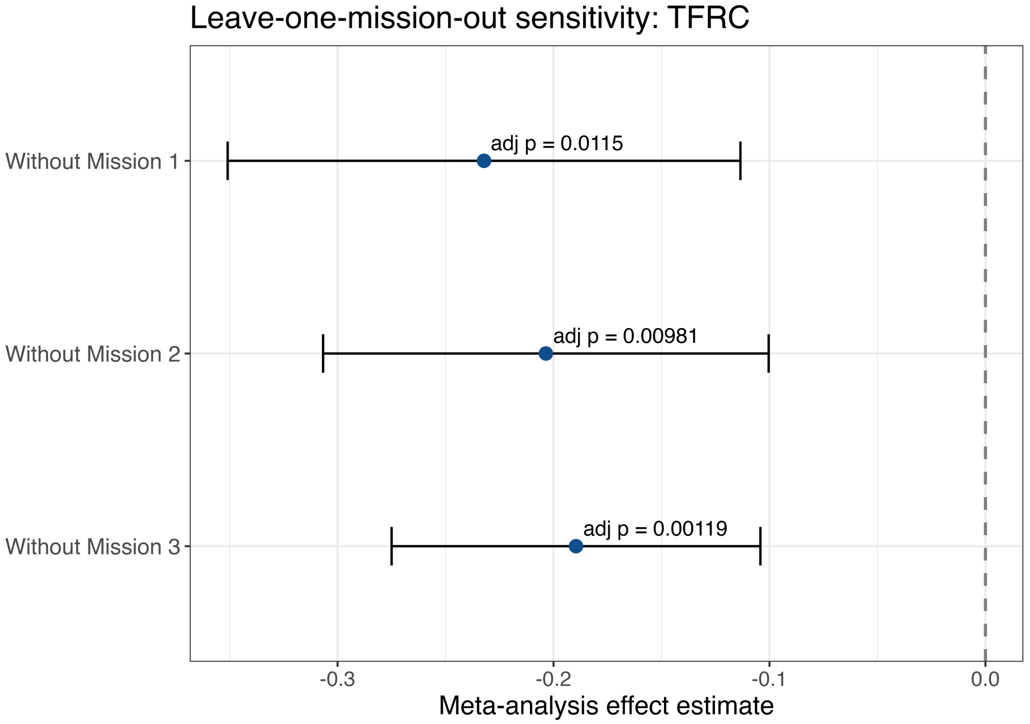

B. CTBS results.

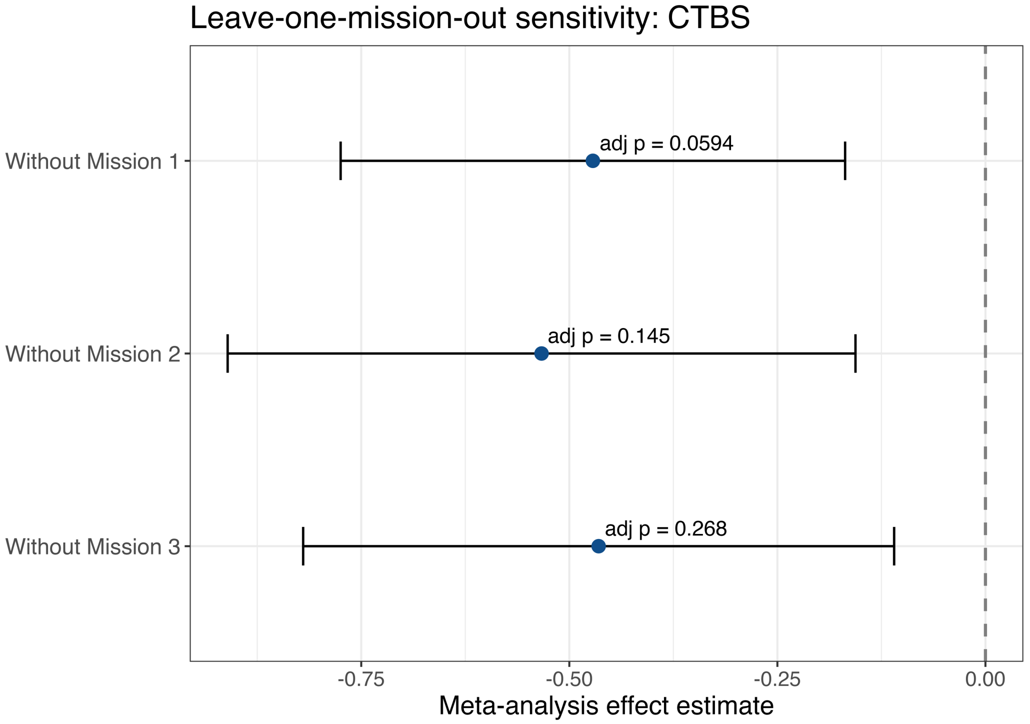

**Supplemental Figure 8.** Results of leave-one-mission-out (LOMO) analyses. Analysis of the effect of KMP (A) or the interaction between KMP and spaceflight (B) across all analytes retained in PBMC specimens after removal of the listed mission, meta-analyzed against results from CD34 and HEP culture results.

**Supplemental Table 23.** Sensitivity testing results for KMP effect across all analytes that passed inclusion criteria in solely PBMC specimens or the meta-analysis. Sub-table mission naming refers to tables where that mission was left out.

**Supplemental Table 24.** Sensitivity testing results for KMP-spaceflight interaction effect across those analytes that passed inclusion criteria in the meta-analysis, focusing on analytes that were significantly differentially abundant given the effect of spaceflight. Sub-table mission naming refers to the mission that was left out. Number of cell types refers to the number of cell types used for the analysis, sum of weights represents the precision of the pooled estimate for the analyte, the Q value represents Cochran’s Q, and $I^2$ represents a quantification of Q.

**Supplemental Table 25.** Sensitivity testing results for KMP effect upon varying variables used in limma model. Number of cell types refers to the number of cell types used for the analysis, sum of weights represents the precision of the pooled estimate for the analyte, the Q value represents Cochran’s Q, $I^2$ represents a quantification of Q, and model refers to the covariates included in the model.

A. TFRC results.

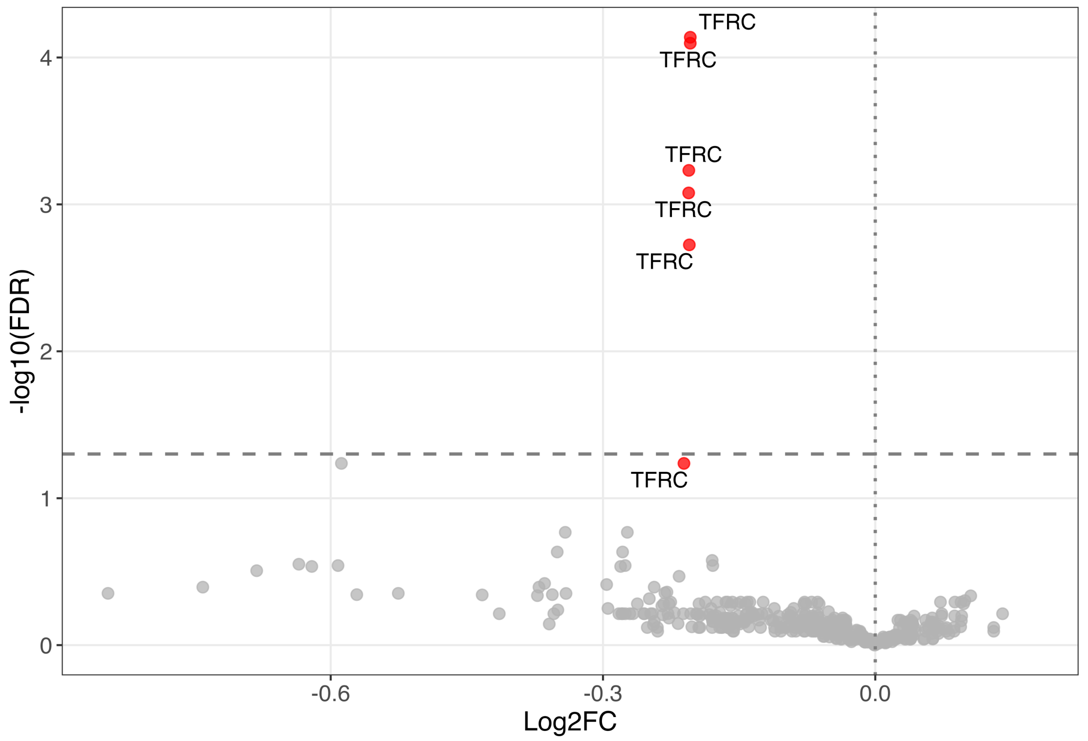

B. CTBS results.

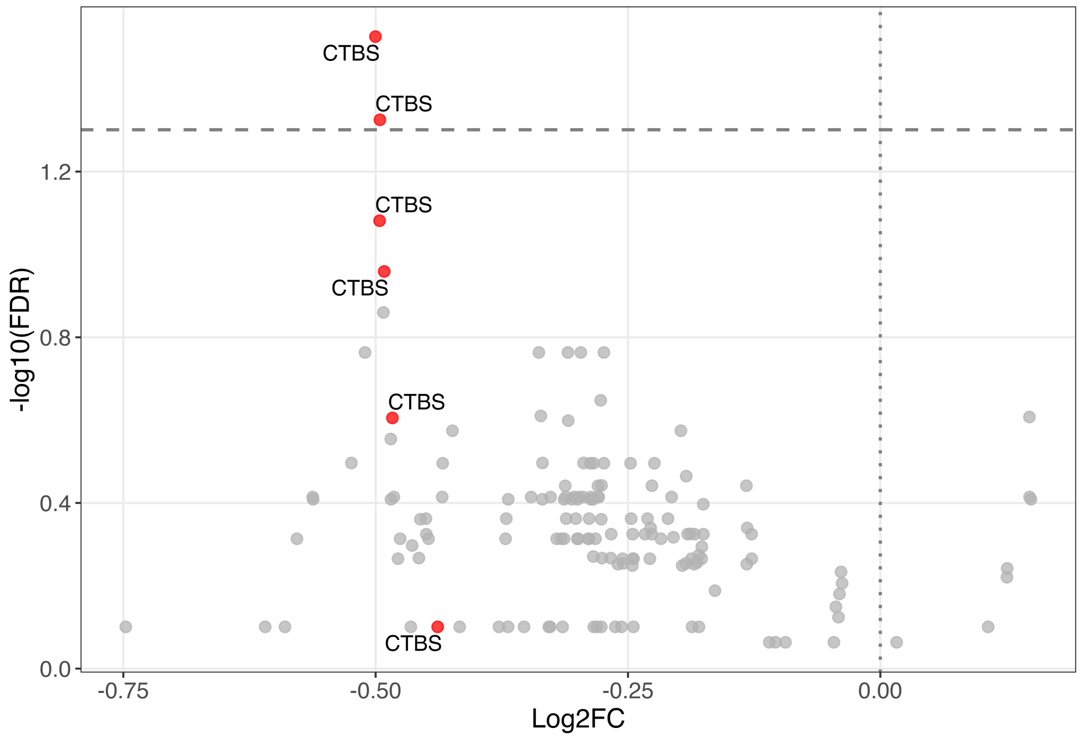

**Supplemental Figure 9.** Results of model variation for meta-analyzed results. The two significant CTBS models included the complete model and the model solely accounting for mission effect without considering the effect of plate. Non-significant models, in order, included plate-only, no covariates, mission and plate while not accounting for the donor of the PBMC aliquot, and not accounting for the donor of the PBMC aliquot while not including other covariates.

**Supplemental Table 26.** Sensitivity testing results for KMP-spaceflight interaction effect upon varying variables used in limma model. Number of cell types refers to the number of cell types used for the analysis, sum of weights represents the precision of the pooled estimate for the analyte, the Q value represents Cochran’s Q, $I^2$ represents a quantification of Q, and model refers to the covariates included in the model.
